# Functional dual block of Schwann cell PIEZO1 and PIEZO2 desensitizes mechanical pain hypersensitivity

**DOI:** 10.64898/2026.12.20.775591

**Authors:** Seung Min Shin, Brandon Itson-Zoske, Lin Qi, Xiaolin Wu, Dongmen Chao, Seung-Keun Hong, Fan Fan, Jianguo Cheng, Hu Yang, Hongwei Yu

**Affiliations:** Department of Anesthesiology, Medical College of Wisconsin, Milwaukee, WI 53226, USA; Joint Department of Biomedical Engineering, Marquette University and Medical College of Wisconsin, Milwaukee, WI 53226, Milwaukee, WI 53226, USA; Department of Orthopedic Surgery, Affiliated Hospital of Qingdao University, Qingdao Medical College, Qingdao University, Qingdao, 266071, China; Department of Physiology, Medical College of Georgia, Augusta University, Augusta, GA 30912, USA; Department of Pain Management and Neurosciences, Neurological Institute, Cleveland Clinic, Cleveland, OH44195, USA

**Keywords:** PIEZO1 and PIEZO2, Neuropathic pain, Schwann cells, Peptide aptamer, Adeno-associated virus, Molecular therapy

## Abstract

We identified conserved short peptide aptamers from PIEZO1/2 proteins (PZ1iPA and PZ2iPA, respectively) that elicit comparable functional blockade of PIEZO1/2 in multiple cell types that co-express PIEZO1/2. PZ1iPA and PZ2iPA contain a homologous phosphatidylinositol phosphate-binding domain that is critical for their blocking effects. We packaged an adeno-associated virus (AAV)-GFP-PZ1iPA using the Schwann cell (SC)-tropic serotype AAVolig001 (AAVolig001-PZ1iPA) and injected it into the sciatic nerve in rats immediately after induction of common peroneal nerve injury (CPNI). Mechanosensitivity was evaluated using mild (allodynia) and noxious (hyperalgesia) mechanical stimuli over 8 weeks. Results showed that CPNI-induced mechanical hypersensitivity developed to a significantly lesser extent in CPNI rats treated with AAVolig001-PZ1iPA than in controls, with comparable magnitudes and time courses in males and females. We confirmed AAVolig001-PZ1iPA-mediated selective expression of PZ1iPA in myelinating and non-myelinating SCs, and functional inhibition of PIEZO1/2 activity in isolated SCs. Additionally, targeted block of PIEZO1/2 in nociceptive SCs (nSCs) by subcutaneous injection of AAVolig001-PZ1iPA attenuated TNFα-, NGF-, and carrageenan-induced mechanical hypersensitivity. Together, this study identified the sequence- and function-conserved PZ1iPA and PZ2iPA from PIEZO1/2 proteins and showed that expressing a dual PIEZO1/2 inhibitory peptide in SCs mitigates mechanical pain hypersensitivity, supporting a crucial role for SC-PIEZO1/2 channels in peripheral nociceptive mechanobiology.

## Introduction

PIEZO1 and PIEZO2 (collectively, PIEZO1/2) are related mechanosensitive ion channels that sense mechanical stimuli across various tissues.^1^ In the peripheral nervous system (PNS), both PIEZO1/2 channels are co-expressed not only by primary sensory neurons (PSNs) but also by Schwann cells (SCs), including myelinating SCs (mSCs), non-myelinating SCs (nmSCs), and cutaneous nociceptive SCs (nSCs).^2,3^ SCs are inherently mechanosensitive, and emerging research highlights that the coordinated interplay of SCs-PIEZO1/2 channels acts as a crucial regulatory axis across several key physiological processes in the PNS, including myelination, regulation of sensory neuron function, and mechanical sensation.^4,5^ We have shown that AAV-mediated RNAi targeting PIEZO1 in SCs partially reverses mechanical pain hypersensitivity in rats. The results suggest that SCs-PIEZO1/2 channels exert complementary effects (functional redundancy) and that a combined block of SCs-PIEZO1/2 is required for effective mechanical pain analgesia after nerve injury. A dual PIEZO1/2 block in the pain-related cells co-expressing PIEZO1/2 emerges as an effective therapeutic strategy for diseases characterized by mechanical hypersensitivity.^6,7^

Intrinsically disordered regions (IDRs) of ion channel proteins, including PIEZO1/2, are commonly engaged in promiscuous interactomes that regulate multiple signaling pathways and are recognized as promising new drug targets.^8^ Small peptides derived from the IDRs of pain-associated ion channels that act as functionally inhibitory peptide aptamers (iPAs) are highly effective and selective, enabling blockade of specific nociceptive signaling. PIEZO1/2 channels are large transmembrane ion channels that contain significant IDRs, particularly in their intracellular domains.^9–11^ These IDRs control key features of the mechanically gated PIEZO channels.^11^ By targeting the IDRs, we identified a short peptide derived from the PIEZO1 protein near the pore region (named PIEZO1 inhibitory peptide aptamer, PZ1iPA) that potently inhibits the Yoda1 (PIEZO1-agonist)-activated PIEZO1 channel. The amino acid (aa) sequence of PZ1iPA is highly conserved with the corresponding PIEZO2 sequence, and the PIEZO2-derived peptide (PZ2iPA) also inhibits the PIEZO1 channel. Expression of PZ1iPA and PZ2iPA (collectively, PZ1/2iPAs) in Neuro-2a (N2A) cells, human Merkel cells, human chondrocytes, and human SCs blocks mechanically activated (MA) PIEZO1/2 currents (I_PZ_). These results support the potential druggability of PZ1/2iPAs for developing dual-functional PIEZO1/2 inhibitors.

We selected PZ1iPA to assess its effects on peripheral nerve mechanosensation via in vivo AAV-mediated selective dual-block of PIEZO1/2 in SCs. We developed an AAV-encoded GFP-fused PZ1iPA driven by a constitutive CBA promoter and packaged with a Schwann cell-tropic serotype AAVolig001 (AAVolig001-PZ1iPA), which shows primary tropism for SCs, including mSCs and nmSCs, after sciatic nerve injection.^12^ AAVolig001-PZ1iPA was injected into the unilateral sciatic nerve in rats immediately after induction of common peroneal nerve injury (CPNI). Mechanosensitivity was evaluated using mild and noxious mechanical stimuli over 8 weeks. Results showed reduced development of mechanical allodynia and hyperalgesia after CPNI in AAVolig001-PZ1iPA-treated rats, compared with control rats, with comparable magnitudes and time courses in males and females. We confirmed selective PZ1iPA expression in mSCs and nmSCs in vivo and functional PIEZO1/2 blockade in isolated SCs after treatment. Additionally, targeted PIEZO1/2 blockade in nociceptive SCs (nSCs) by subcutaneous injection of AAVolig001-PZ1iPA attenuated TNFα-, NGF-, and carrageenan-induced mechanical hypersensitivity. Together, we identified dual PIEZO1/2-blocking peptide aptamers from PIEZO proteins, and AAV-mediated PIEZO1/2 functional blocking selectively in SCs effectively mitigates mechanical pain hypersensitivity. These data combined support a critical role of SCs-PIEZO1/2 in peripheral mechanobiology.

## Results

### Targeting IDRs identifies conserved PIEZO1/2 dual-blocking peptides

We designed candidate iPAs using an a priori strategy to identify short linear and functional disordered peptides within intrinsically disordered domains (IDDs),^13^ initially from PIEZO1 protein IDRs, based on the hypothesis that PIEZO1-IDDs contain functional sequences that modulate PIEZO1 channel function. We analyzed the full-length human PIEZO1 protein sequence (UniProt Q92508, uniprot.org) using DisorderEd PredictIon CenTER (DEPICTER), which combines 10 popular algorithms for IDR prediction within the primary sequence, based on amino acid (aa) biophysical features for the protein disordered ensemble.^14^ Results return a score between 0 and 1 for each residue, indicating the degree to which a given residue is part of an ordered or disordered region (residues with scores >0.5 are considered disordered). Results revealed clear order-to-disorder transitions where PIEZO1 transmembrane (TM) domains and intracellular portions meet, and IDR scores indicate that PIEZO1 intracellular and terminal regions are disordered. Specifically, the most extensive IDRs are in the intracellular loops (ICLs), while transmembrane (TM) domains are highly ordered. We also used DEPICTER to predict PIEZO2 protein IDRs, which showed IDR distribution profiles comparable to those of PIEZO1 (**Fig. S1**).

PIEZO1 and PIEZO2 are highly conserved in their C-terminal pore-forming modules, and the C-terminal pore region of PIEZO channels is essential for gating and conduction.^15^ We selected three disordered peptides (PZ1pep1-3) near the PIEZO1 pore region in the C-terminus of PIEZO1 for testing, along with an ordered C-terminal peptide (PZ1pep4) (**Fig**. **S1**). The DNA sequences coding these peptides were cloned into an AAV expression plasmid, in which a hybrid human cytomegalovirus enhancer/chicken β-actin (CBA) promoter drives GFP-fused peptide expression, and then each plasmid was transfected into the PIEZO1/2-expressing HELA cells to test their effects on PIEZO1 function by Yoda1-stimulated microfluorimetric intracellular Ca^2+^ (Ca_i_^2+^) transient imaging (Ca_i_^2+^ imaging). Results confirmed that PZ1pep2 and PZ1pep3 inhibited PIEZO1 activity, with PZ1pep3 exhibiting a dramatic block of Yoda1-evoked Ca_i_^2+^ transients (**Fig. S2**). PZ1pep3 sequence, derived from the PIEZO1 outer leaflet anchor domain near the pore region, shows highly homologous to the corresponding sequence in the PIEZO2 protein, suggesting a potential for this peptide in affecting both PIEZO1 and PIEZO2 channels (**Fig**. **1**). We next focused on characterizing the PZ1pep3 from PIEZO1 (renamed PZ1 inhibitory peptide aptamer, PZ1iPA) and a sequence-conserved peptide from PIEZO2 (named PZ2iPA), using non-functional PZ1pep4 as a negative control.

**Figure 1.**
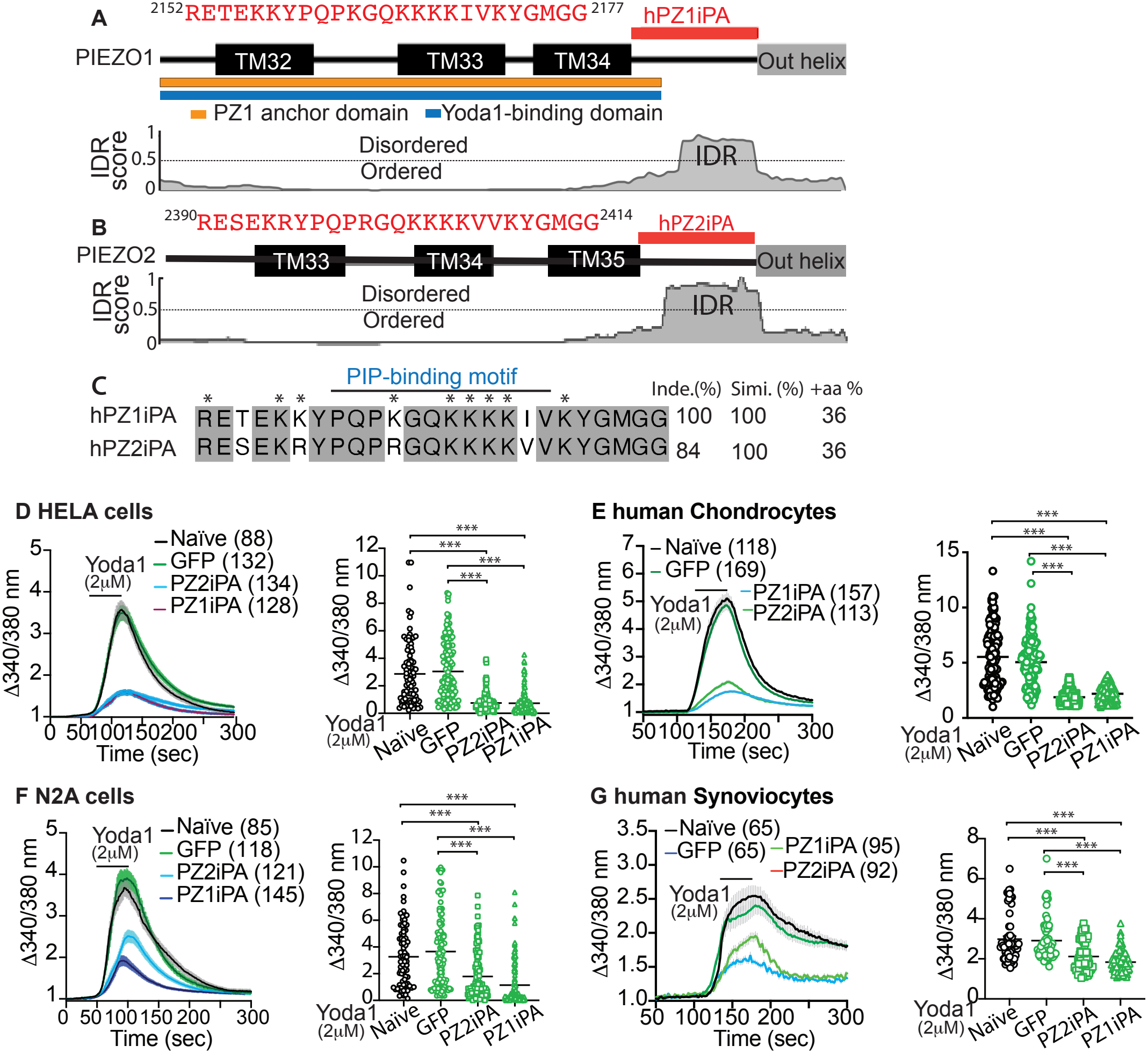
Design and calcium imaging test of PZ1iPA and PZ2iPA. **(A)** PZ1iPA (red bar and sequence on the top) is derived from an intracellular loop linking putative TM34 and outer helix of human PIEZO1. The putative Yoda1-binding domains and PIZEO1 anchor domain are highlighted. PZ1iPA (25aa) is highly disordered (bottom). **(B)** PZ2iPA (red bar and sequence on the top) is derived from an intracellular loop linking putative TM35 and outer helix of human PIEZO2. PZ2iPA (25aa) is highly disordered (bottom). (**C**) PZ1iPA and PZ2iPA are highly conserved, and each contains 36% basic aa (lysine and arginine) and a conserved PIP2-binding domain (PBD). (**D-G**) Calcium imaging traces (left) and quantification of Yoda1-stimulated intracellular calcium (Ca_i_^2+^) increases in the HELA cells (**D**), human chondrocytes (**E**), mouse N2A cells (**F**), and human Schwann cells (**G**), after transfection with GFP, GFPPZ1iPA, and PZ2iPA, compared to naïve cells. *** denotes p<0.001, one-way ANOVA and Tukey post hoc.

### PZ1iPA and PZ2iPA inhibit both PIEZO1 and PIEZO2 channel activities

We first tested PZ1iPA and PZ2iPA (collectively, PZ1/2iPAs) for their ability to block Yoda1-activated Ca_i_^2+^ imaging in multiple cell types that co-express PIEZO1/2, including HELA cells, human chondrocytes, Neuro-2a (N2A) cells, and human synoviocytes, to ensure that the observed biological effect is a generalized response rather than restricted to a single cell line. Transfection with either PZ1iPA or PZ2iPA, followed by Yoda1-stimulated Ca_i_^2+^ imaging, confirmed that PZ1/2iPAs blocked Yoda1-activated PIEZO (PIEZO1) channel activity in these cells (**Fig**. **1**). A recent study shows that Yoda1 molecules agonize PIEZO2 channels, challenging the long-held belief that Yoda1 exclusively activates PIEZO1,^16^ although this finding requires substantial biochemical, electrophysiological, and structural corroboration.

We next recorded endogenous mechanically activated (MA) inward PIEZO currents (MA-I_PZ_) induced by mechanical cell indentation using the conventional whole-cell patch-clamp configuration, as described previously.^3^ We successfully recorded MA-I_PZ_ in N2A cells, human Merkel cells (MCC13), human chondrocytes, and human Schwann cells, with rapid activation in all cells but distinct rapidly-adapting (RA), intermediated-adapting (IA), and slowly-adapting (SA) inactivation phenotypes in a cell-type-specific manner (**Fig**. **2**). PIEZO1 and PIEZO2 are mechanically activated ion channels that shape MA-I_PZ_, and their functional contributions vary by cell type because of distinct inactivation kinetics, auxiliary protein-mediated regulation, expression ratios, and localized mechanical properties of the plasma membrane.^1^ RA MA-I_PZ_ dominate in N2A cells that co-express Piezo1/2 channels with Piezo1 dominance,^1,17^ whereas mixed biphasic MA-I_PZ_ comprising IA- and SA-inactivation components was consistently observed in human Merkel cells (MCC13) and human chondrocytes. Human Schwann cells exhibit robust, mixed biphasic MA-I_PZ_ inactivation components comprising rapidly adapting (RA) and very slow or non-inactivating phenotypes (with current remaining at the end of the poking stimulus), a pattern comparable to MA-I_PZ_ oligodendrocytes.^18^ All these cells tested co-express PIEZO1/2 channel proteins but show different inactivation phenotypes. Recent studies show that PIEZO1/2 inactivation kinetics are tightly regulated by PIEZO channel auxiliary proteins, such as PTAPs (Piezo and Transcription Factor Auxiliary Proteins), which are composed of MyoD (myoblast determination) family inhibitor proteins (MDFIC, MDFIC2, and MDFI).^18,19^ PTAPs are widely expressed in various neuronal and non-neuronal cells, act as essential auxiliary subunits that physically bind to PIEZO1/2 mechanosensitive ion channels, and play a critical role in regulating endogenous PIEZO1/2 inactivation.^19,20^ We determined MDFI and MDFIC protein expression in N2A cells, HELA cells, MCC13 cells, human chondrocytes, and human Schwann cells (all these cells co-express PIEZO1/2) by immunoblotting. Results showed no MDFIC or MDFI detection in N2A cells, while various MDFI and/or MDFIC protein levels were detected in HELA cells, human Merkel cells (MCC13), human chondrocytes, and human Schwann cells (**Fig**. **3**). Interrogation of the single-cell RNA sequencing data reused from GenBank GEO DataSets reveal, while not consistent with the western blot protein abundances,^21^ very low or undetectable MDFI and MDFIC transcripts in N2A cells (**Fig**. **S3**), which may contribute to RA MA-I_PZ_ for endogenous PIEZO1/2 current in N2A cells^17,19,22(GSE301482).^ The relative contribution of endogenous MDFI and/or MDFIC to the distinct inactivation kinetics of Merkel cells, chondrocytes, and Schwann cells needs further investigation, such as MDFI and/or MDFIC deletion, which is beyond the scope of this study. Notably, MA-I_PZ_ peak density is much higher in human Schwann cells than in other cells recorded under comparable conditions in this study. Importantly, PZ1/2iPAs blocked MA-I_PZ_ activation and inactivation with comparable inhibitory effects in N2A cells, MCC13 cells, human chondrocytes, and human Schwann cells.

**Figure 2.**
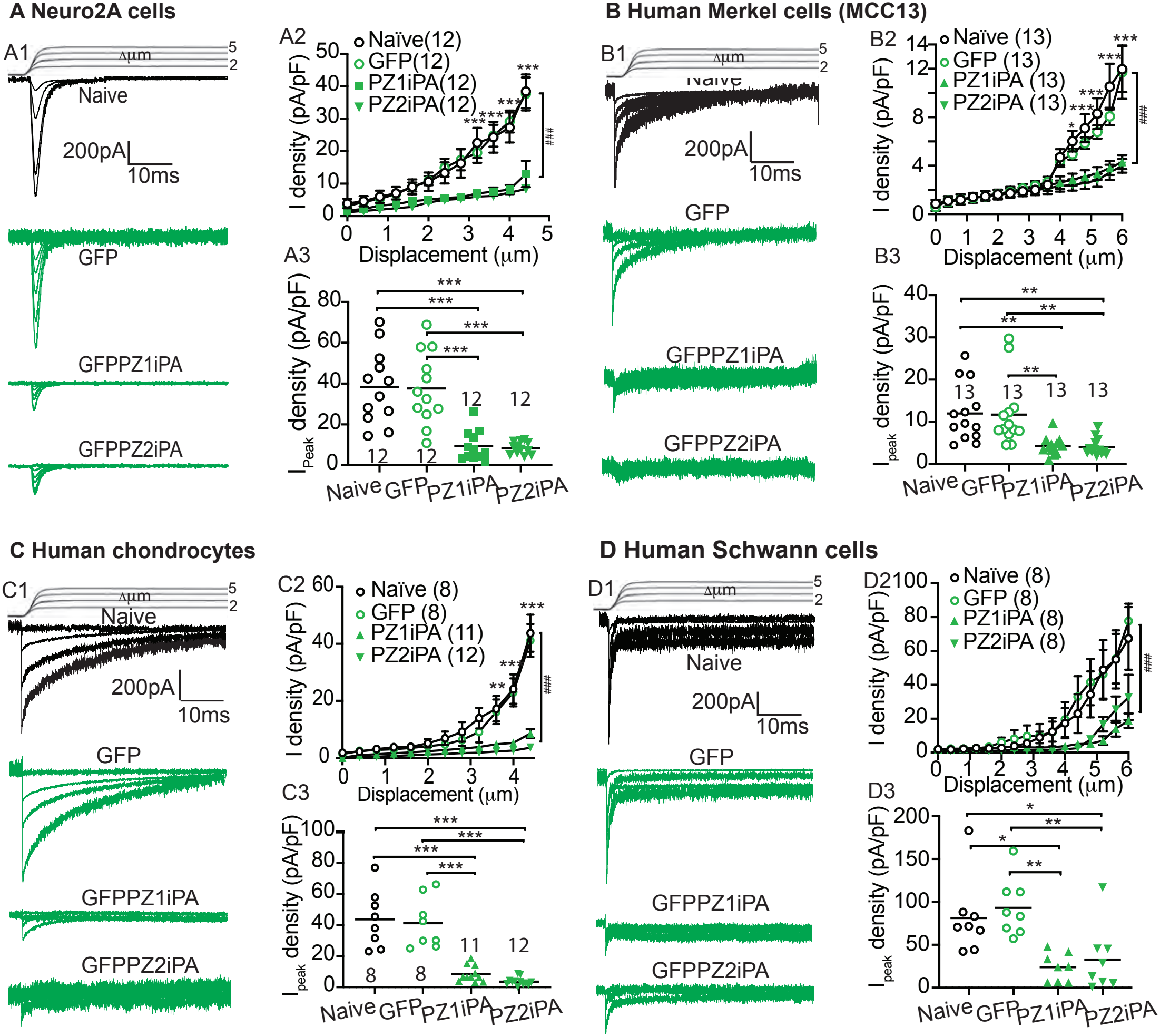
Whole-cell patch-clamp recordings of PZ1/2iPAs on endogenous MA-evoked PIEZO currents (MA-I_PZ_). (**A**-**D**) Whole-cell patch-clamp MA-I_PZ_ recordings in N2A cells (**A**), human Merkel (MCC13) cells (**B**), rat Schwann cells (**C**), and human Schwann cells (**D**). MA-I_PZ_ traces (**A1**-**D1**) elicited by cell indentation at Vh = −80 mV, corresponding averaged indentation and response curves (**A2**-**D2**) with inserts of time/current scales, and quantification of MA-I_PZ_ peak density (**A3**-**D3**) in naïve cells and cells transfected with GFP, PZ1iPA, and PZ2iPZ, respectively, as indicated in each cell type. *, **, *** denote p<0.05, 0.01, and 0.001, two-way ANOVA and Tukey post hoc of MA-I_PZ_ responses to cell indentation forces (μm); and ### denotes main effects of averaged indentation and response curves (**A2**-**D2**).

**Figure 3.**
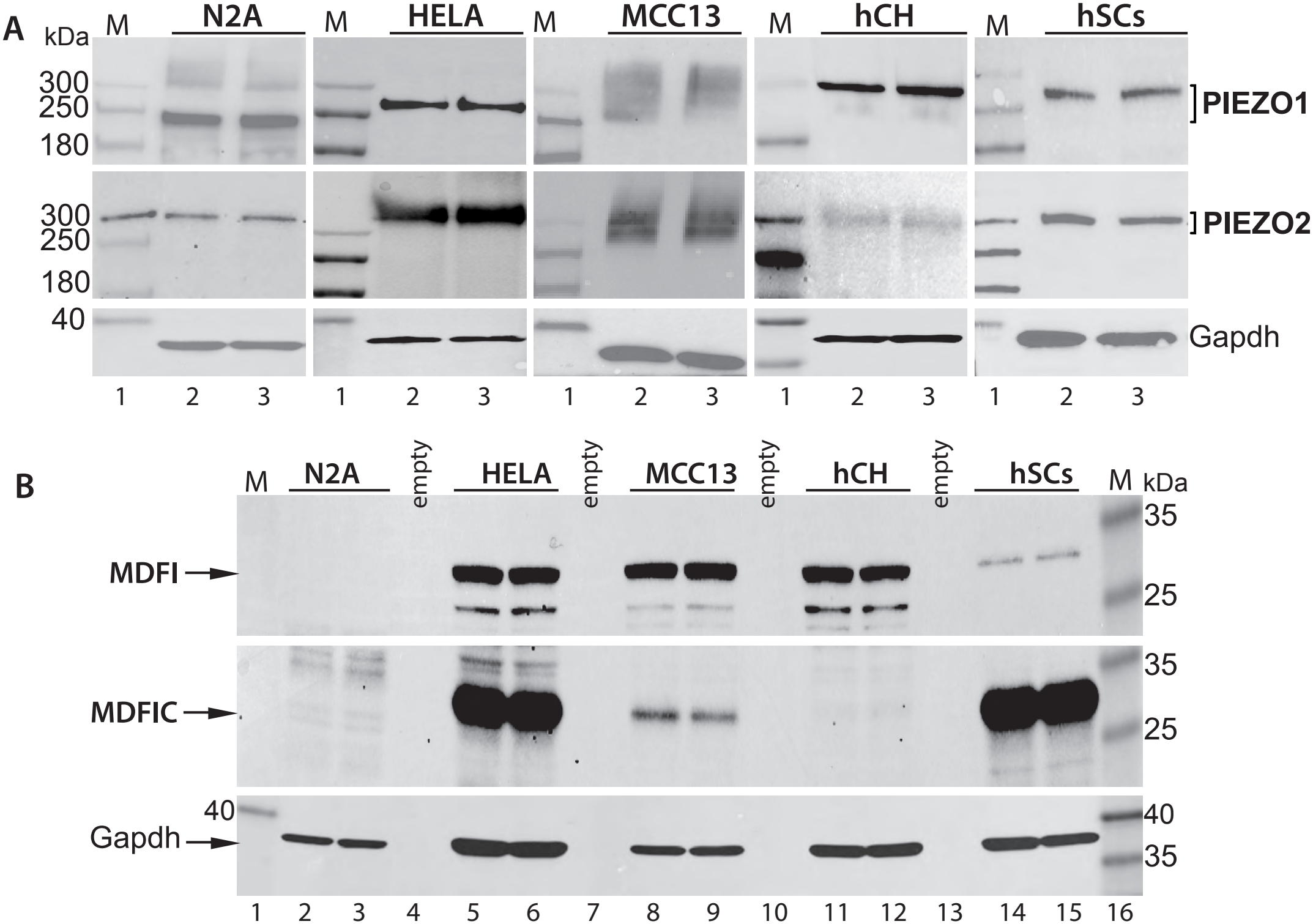
Immunoblots of endogenous PIEZO1/2 and MDFI/MDFIC expression in the selected cell lines. (**A**) Panels show immunoblots of endogenous PIEZO1 (top) and PIEZO2 (middle) in the cell lysates of N2A, HELA, human Merkel MCC13, human chondrocytes (hCH), and human Schwann cells (hSCs), as indicated. Gapdh was used as the loading control. (**B**) Panels show immunoblots of endogenous MDFI (top) and MDFIC (middle) in the cell lysates of N2A, HELA, MCC13, hCH, and hSCs, as indicated. Gapdh was used as the loading control.

### PBD is critical for dual blocking of PIEZO1/2 by PZ1/2iPAs

As shown in **Fig**. **1**, PZ1iPA and PZ2iPA contain a conserved, naturally lipidated phosphatidylinositol phosphate (PIP)-binding domain (PBD), and a cluster of lysine (K) residues within the PZ1/2iPAs is a critical PIP-binding site,^23,24^ essential for structural integrity, mechanogating, and disease-associated signaling.^25^ A gain-of-function mutation with a consecutive four-K in-frame deletion in human PIEZO1 causes dehydrated hereditary stomatocytosis (DHS),^26^ probably through loss of PIP_2_ regulation.^27^ Engineered synthetic PZ1/2iPAs may confer different biological functions from the parent PIEZO1/2 proteins. To investigate whether the PBD is functionally important for PZ1/2iPAs, we generated four consecutive plus an adjacent K-to-alanine (A) substitutions in the PBD of PZ1iPA by site-directed mutagenesis to neutralize positive charges, yielding PZ1iPA^mut^. GFP-fused PZ1iPA, PZ2iPA, and PZ1iPA^mut^ were transfected into HELA cells that highly co-express PIEZO1 and PIEZO2 (**Fig**. **3**). GFP affinity co-immunoprecipitation (Co-IP) was performed to purify GFP, PZ1/2iPAs, and PZ1iPA^mut^ from the transfected HELA cells, followed by a PIP-binding assay using an Echelon PIP strip and immunoblot for PIEZO1/2 detection in the affinity Co-IP pull-down samples, as described previously.^28^ Results showed that PZ1iPA and PZ2iPA bound comparably and strongly to anionic PIP1, PIP2, and PIP3 species, phosphatidic acid (PA), and phosphatidylserine (PS), and the affinity pull-down of PZ1iPA^mut^ showed no clear binding to lipid spots, comparable to the GFP control. Immunoblotting was performed to determine PZ1/2iPA interaction with endogenous full-length PIEZO1/2 in Co-IP samples from HELA cells using specificity-verified PIEZO1/2 antibodies, ^2,3,12^ and the data revealed clear binding of PZ1iPA and PZ2iPA to endogenous PIEZO1 and PIEZO2, respectively, while binding to PIEZO1/2 was eliminated in PZ1iPA^mut^, suggesting that PIPs mediate PZ1/2iPA binding to full-length PIEZO1/2. Functional effects were assessed using patch-clamp recordings to compare MA-I_PZ_ in rat Schwann cells of naïve, cells expressing GFP, PZ1iPA, PZ2iPA, and PZ1iPA^mut^, and the results showed that PZ1/2iPAs block MA-I_PZ_ activation/inactivation as shown in **Fig**. **2**, whereas PZ1iPA^mut^ exhibited no channel-inhibitory effect, compared to naïve and GFP-expressing cells (**Fig**. **4**). These data indicate the critical role of the conserved PBD within PZ1/2iPA peptides that interact with endogenous full-length PIEZO1/2, likely via PIP-binding of PZ1/2iPAs, and that PZ1iPA (likely PZ2iPA) blockade of MA-I_PZ_ activation/inactivation is highly sensitive to PIP (and PA and PS) because neutralization of these K residues eliminated PIP (PA and PS) binding, in parallel, PIEZO1/2 channel blockade.

**Figure 4.**
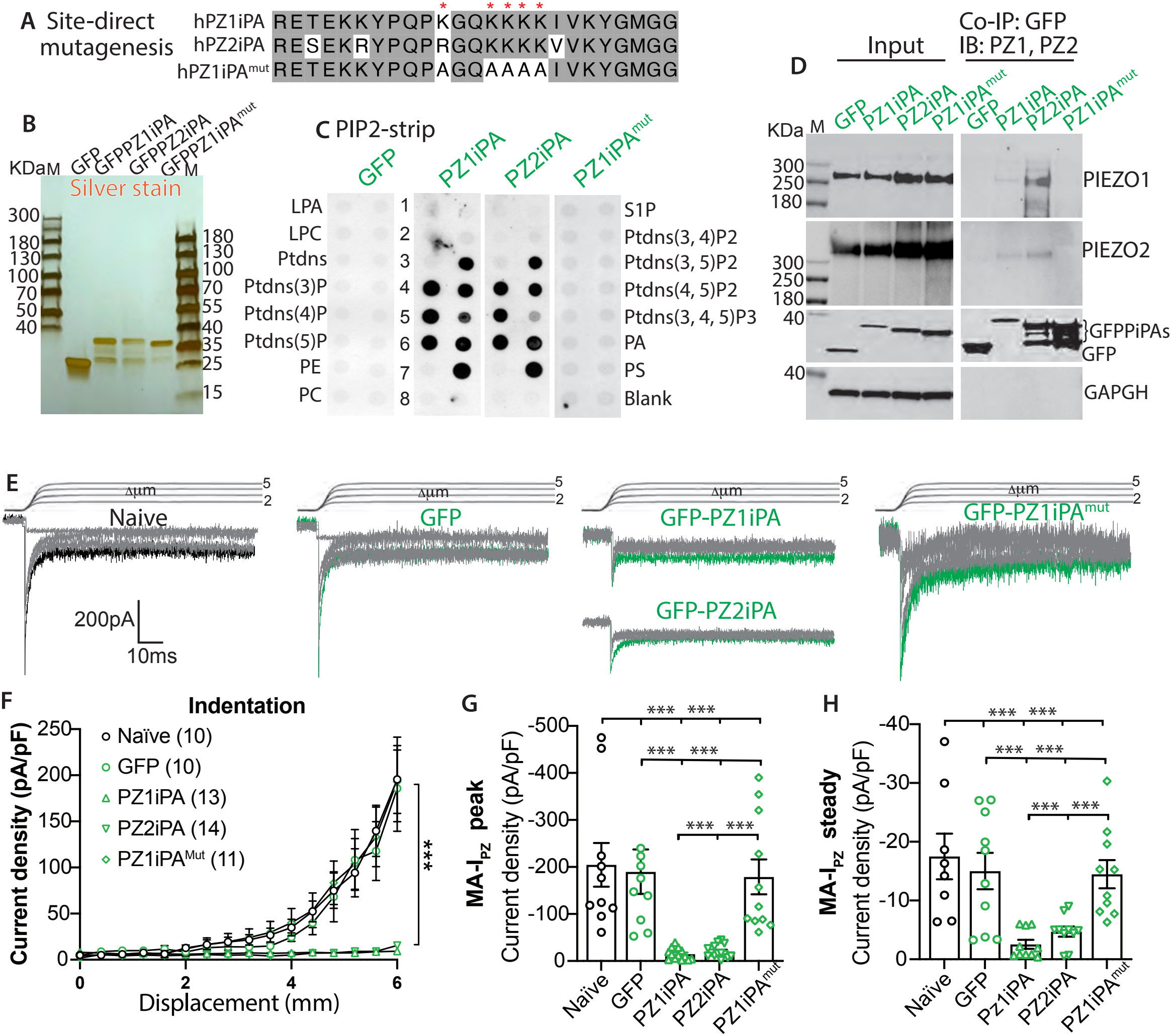
Characterization of PBD role in dual block of PIEZO1/2 function by PZ1/2iPA. (**A**) Amino acid sequence alignment of PZ1iPA, PZ2iPA, and PZ1iPA^mut^. (**B**) Silver stain on 1D SDS-PAGE gel of GFP-affinity pulldown beads (10 μL for each lane) prepared from HELA cells transfected with GFP, GFPPZ1iPA, GFPPZ2iPA, and GFPPZ1iPA^mut^. (**C**) PIP binding assay of GFP-affinity pulldown beads of GFP, GFPPZ1iPA, GFPPZ2iPA, and GFPPZ1iPA^mut^ using PIP2 strips. (**D**) Immunoblots of PIEZO1, PIEZO2, GFP, and Gapdh of inputs (cell lysates, left panels) and GFP-affinity pulldown beads (right panels). (**E-H**) MA-I_PZ_ traces from whole-cell patch-clamp recordings elicited by step indentation at constant Vh = −80 mV in naïve and transfected rat Schwann cells with GFP, GFPPZ1iPA, GFPPZ2iPA, and GFPPZ1iPA^mut^ (**E**), corresponding averaged indentation and response curves (**F**); *** denote p<0.001, two-way ANOVA, main effects of naïve, GFP, and GFPPZ1iPA^mut^ compared with GFPPZ1iPA and GFPPZ2iPA; quantification of MA-I_PZ_ peak density (**G**) and MA-IPZ steady current density (**H**). ***p<0.001, one-way ANOVA and Tukey post hoc.

### AAV-mediated PZ1iPA expression in Schwann cells desensitizes nerve injury-induced mechanical hypersensitivity

Data amassed by in vitro studies support the potential druggability of PZ1/2iPAs for developing dual-functional PIEZO1/2-blocking therapeutics. Because PZ1iPA and PZ2iPA are sequence- and function-conserved, we selected PZ1iPA to assess its effects on peripheral nerve mechanosensation via an in vivo, AAV-mediated, selective dual block of PIEZO1/2 in SCs. We developed an AAV-encoded GFP-fused PZ1iPA driven by a CBA promoter (**Fig**. **S4**), and AAV was packaged with an SC-tropic serotype AAVolig001 (AAVolig001-PZ1iPA), which is a capsid with a chimeric serotype composed of AAV1, −2, −6, −8, and −9 and has exclusive oligodendrocyte tropism after delivery to the brain and primary Schwann cell tropism, including mSCs and nmSCs, after sciatic nerve injection.^12^ We tested the analgesic effects of sciatic nerve injection of AAVolig001-PZ1iPA on a CPNI pain model in both male and female rats, focusing on CPNI-induced mechanical hypersensitivity. Cold hypersensitivity was also tested, as cold potentiates mechanical hypersensitivity via PIEZO1/2.^29,30^ After baseline (BL) sensory behavior tests (hindpaw plantar vF, Pin, and Acetone), rats were randomized to two groups: AAVolig001-PZ1iPA and AAV control. Sciatic nerve injections of either vector were performed immediately after CPNI surgery, and sensory behaviors were then monitored weekly for 8 weeks; thereafter, the animals were euthanized, and tissues were harvested for IHC to assess transgene expression.

The results showed that all rats in both the AAVolig001-PZ1iPA and control groups developed mechanical and cold hypersensitivity after CPNI surgery, including a lowered hindpaw withdrawal threshold in response to non-noxious von Frey (vF) filament stimulation, more frequent hyperalgesia-type responses to noxious mechanical stimulation (Pin), and hypersensitivity to acetone cold stimulation. In CPNI rats treated with AAVolig001-PZ1iPA, hypersensitivity to vF and Pin mechanical stimuli, but not cold stimulation, was significantly attenuated compared with CPNI animals injected with the control vector. AAVolig001-PZ1iPA treatment desensitized mechanical hypersensitivity comparably in males and females (**Fig**. **5**). IHC revealed efficient expression of PZ1iPA (GFP) in the sciatic nerve, with weak fluorescent signals detected in the tibial, sural, and common peroneal nerves collected proximal to the sciatic nerve bifurcation, and no GFP fluorescent signals were detected in lumbar DRG and skin (not shown), as reported previously,^12^ confirming the AAVolig001-PZ1iPA biodistribution within the injected sciatic nerve. GFP immunopositivity colocalized with myelin protein zero (mSC marker) and p75NTR (nmSC marker) but not with NF200 (neuronal axon marker), confirming that GFPPZ1iPA was selectively expressed in mSCs and nmSCs (**Fig**. **6**).

**Figure 5.**
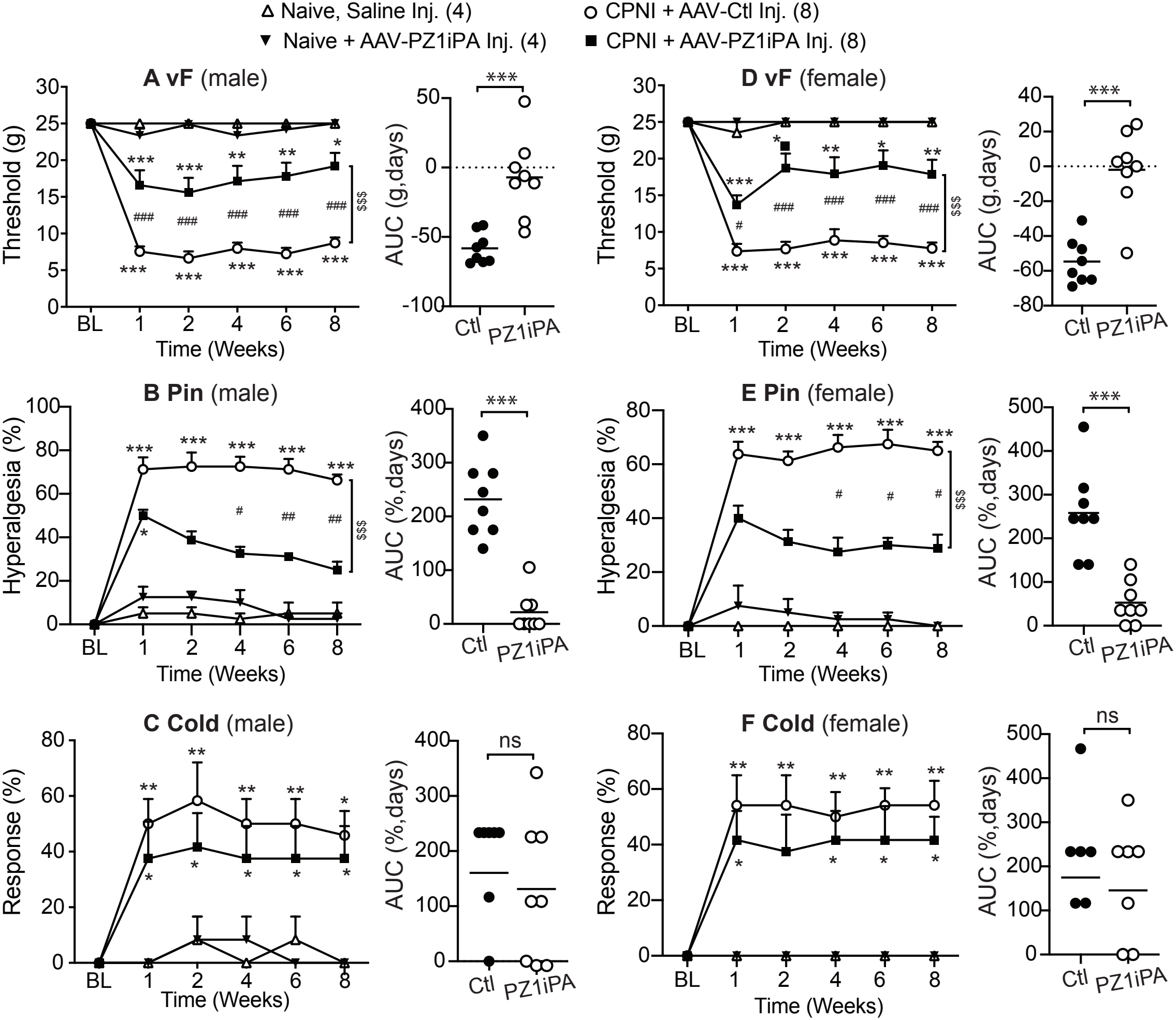
Behavioral evaluation of sciatic nerve delivery of AAVolig001-PZ1iPA in CPNI rats. **(A-F)** The time courses for the grouped averages of sensitivity to vF (**A**), Pin (**B**), and Cold (**C**) of male rats and vF (**D**), Pin (**E**), and Cold (**F**) of female rats, as indicated, before (baseline, BL) and after induction CPNI immediately followed by intrasciatic injection of either AAVolig001-PZ1shRNA1 or AAVolig001-control (Ctl); \**p*<0.05, \*\**p*<0.01 and \*\*\**p*<0.001 for comparisons to BL within group and ^#^*p*<0.05, ^##^*p*<0.01, and ^###^*p*<0.01 for comparisons between groups post AAV injection. Repeated-measures parametric two-way ANOVA for vF and Tukey *post hoc*; and Friedman ANOVA for Pin and Cold tests and Dunn’s *post hoc*. Right panels of **A** to **F** show area under the curve (AUC) calculated using the measures at BL and after vector injection; \*\**p*<0.001, comparisons of AUCs between groups, two-tailed and unpaired Student**’**s t-test (**A** and **D**) and U-test (**B**-**E**), and ns denotes no significance.

**Figure 6.**
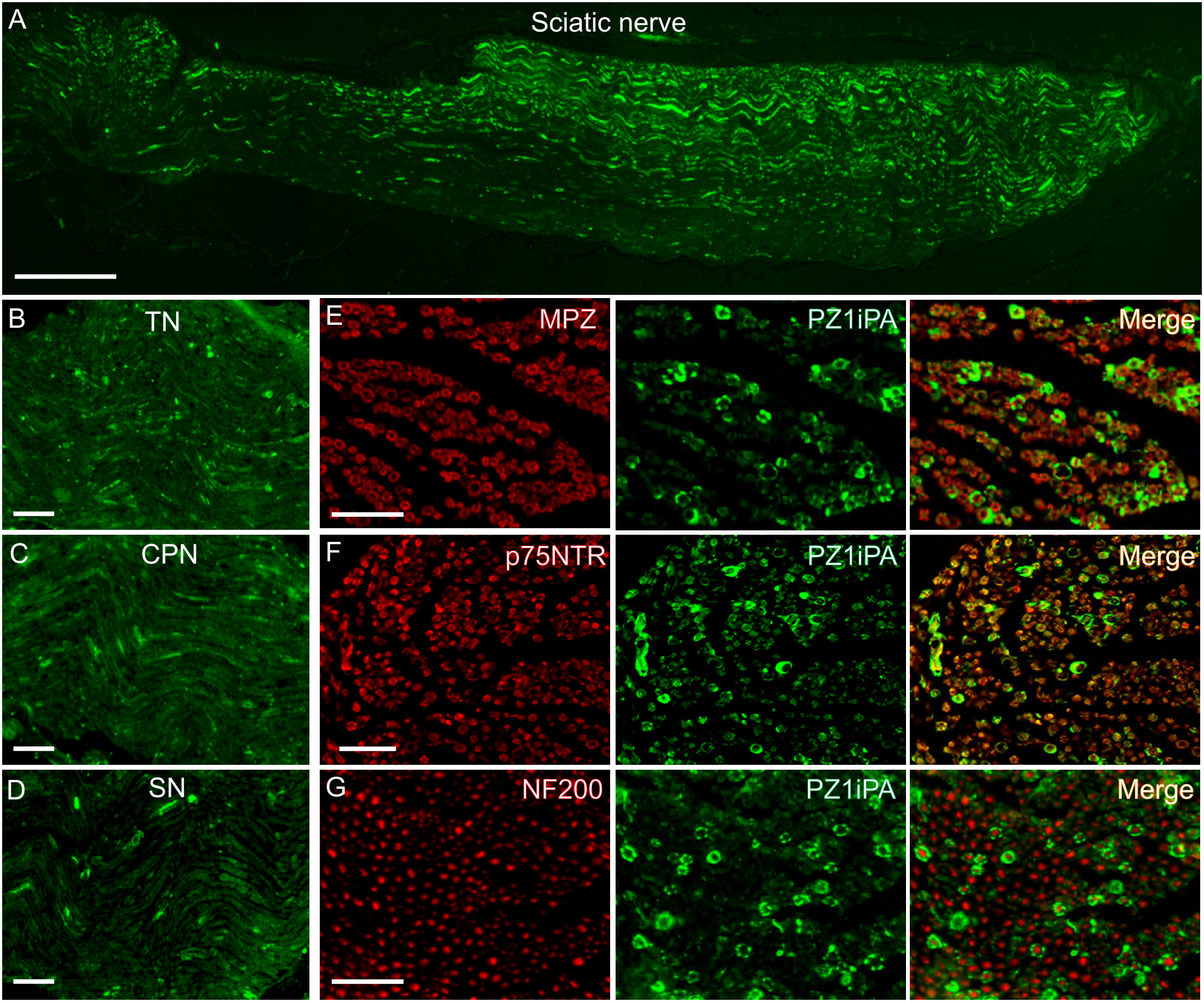
IHC of AAVolig001-PZ1iPA-induced GFP-PZ1iPA expression in the sciatic nerve. Representative GFP-IHC immunostaining images of the sciatic nerve (**A**, longitudinal section), cross-sections of the tibial nerve (TN, **B**), common peroneal nerve (CPN, **C**), and sural nerve (SN, **D**) after 8 weeks of AAVolig001-GFPPZ1iPA treatment (sciatic nerve delivery). Representative montage IHC images illustrate GFP immunopositivity (green), co-labeled with MPZ (mSC marker, red, **E**), p75NTR (nmSC marker, red, **F**), and NF200 (axon marker, red, **G**), showing colocalization in merged images. Antibodies for double labeling are indicated in each montage IHC image. Scales (μM): 500 for A and 50 for B-F, and 100 for. MPZ, myelin protein zero; P75NTR, p75 neurotrophin receptor; and NF200, neurofilament 200.

### Validation of functional inhibition of Schwann cell PIEZO1/2

After the AAV treatment course in male CPNI rats, SCs were isolated from the sciatic nerve ipsilateral to the AAVolig001-PZ1iPA and control AAV injections, and functional PIEZO1/2 inhibition was determined using Yoda1-stimulated Ca_i_^2+^ imaging and patch-clamp recordings of MA-I_PZ_. Results showed that primary cultured SCs (expressing GFP) isolated from control animals exhibited a robust response to Yoda1 stimulation with increased Ca_i_^2+^, whereas this Yoda1-evoked Ca_i_^2+^ response was significantly reduced in SCs expressing PZ1iPA (identified by GFP signals) isolated from the sciatic nerve of animals treated with AAVolig001-PZ1iPA. We characterized MA-I_PZ_ in isolated PZ1iPA-expressing SCs from the rat (male) sciatic nerve, compared with control SCs. Results revealed that control SCs exhibited a robust, mixed biphasic MA-I_PZ_ comprising RA- and SA-inactivation components. PZ1iPA expression reduced both RA and SA components of MA currents (MA-I_PZ_), indicating that PZ1iPA functionally blocks both activation and inactivation of MA-I_PZ_ (**Fig**. **7**).

**Figure 7.**
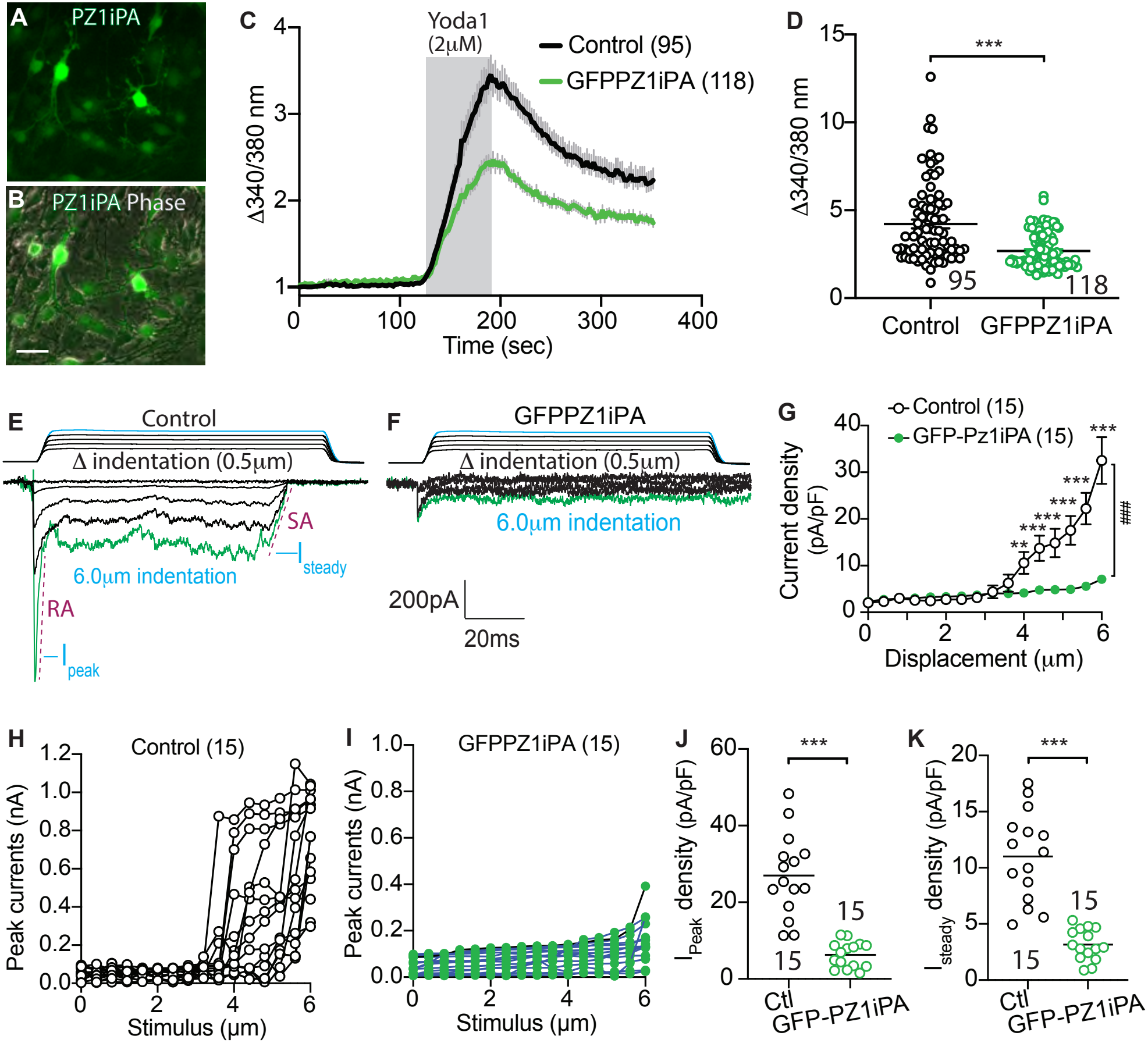
Functional verification of PIEZO1/2 block in the isolated Schwann cells after AAVolig001-GFPPZ1iPA treatment. Images of GFPPZ1iPA expression (**A**) and GFPPZ1iPA/phase overlay (**B**), scale bar: 25 µm. Traces of Yoda1-stimulated (Ca_i_^2+^) transient imaging (**C**) and quantification of peak responses (**D**) from isolated SCs of GFPPZ1iPA and control (GFP). ***p<0.001, two-sided, unpaired Student’s t-test. Representative whole-cell MA-I_PZ_ traces at a holding potential of −80 mV of poking-evoked currents on SCs from control (**E**) and GFPPZ1iPA-expressing (**F**) SCs (inserts: time/current scales), and corresponding averaged indentation and response curves (**G**); ** and *** denote p<0.01 and p<0.001, two-way ANOVA and Tukey post hoc, ### p<0.001, main effects. Whole-cell currents from individual cells from control (**H**) and GFPPZ1iPA-expressing (**I**) SCs were plotted against indentation depth. Quantification of the whole-cell MA-IPZ peak (**J**) and MA-IPZ steady (**K**) currents in control SCs and GFPPZ1iPA-expressing SCs; *** denotes p<0.001, two-tailed and unpaired Student**’**s t-test.

### Targeted dual block of PIEZO1/2 in nociceptive SCs attenuated mechanical hypersensitivity

Nociceptive Schwann cells (nSCs) are a subset of specialized nmSCs located in the subepidermis that sense mechanical nociception and play a crucial role in initiating and transmitting mechanical nociceptive signals.^31^ By IHC, we confirmed enriched PIEZO1/2 expression in the subepidermis of rat hindpaw glabrous skin, consistent with other reports (**Fig**. **8A-D**).^31,32^ PIEZO1/2 channels are essential mechanotransducers, but it remains unclear whether nSC-PIEZO1/2 channels are critical for nSCs in peripheral nerve mechanosensation. Intraplantar administration of NGF-, TNFα-, and carrageenan-induced inflammation sensitizes cutaneous nociceptors and induces local inflammation and peripheral pain sensitization.^33,34^ We tested whether selective blockade of nSCs-PIEZO1/2 attenuates peripheral mechanical hypersensitivity induced by intraplantar injection of NGF, TNFα, and carrageenan by selectively expressing PZ1iPA in nSCs via delivery of AAVolig001-PZ1iPA into the subepidermal spaces of rat hindpaw glabrous skin. Results showed that subcutaneous pre-injection of AAVolig001-PZ1iPA (2×10^11 GC viral particles/20uL) induced GFPPZ1iPA expression (2∼6 weeks after injection) selectively in Sox10, S100, and HDAC8 (nSC markers) positive subepidermal nSCs,^31,35^ without GFP being detected in the SCs within subcutaneous (SQ) nerve fascicles, probably due to the barrier of the paraneural fascial sheath around the deeper nerve fascicles. Peripheral mechanical hypersensitivity induced by intraplantar injection of NGF (1μg), TNFα (5ng), and Carrageenan (1mg) 2∼6 weeks after AAVolig001-PZ1iPA delivery was attenuated compared with the controls in both male and female rats (**Fig**. **9**). Intraplantar injection of NGF, TNF-α, and Carrageenan sensitizes peripheral nociceptor terminals by lowering their activation thresholds and increasing membrane excitability.^36,37^ Our data indicate that nSCs are involved in the process. These findings define nSCs-PIEZO1/2 as important pathological drivers of intraplantar injection-induced inflammatory mechano-hypersensitization by NGF, TNFα, and carrageenan.

**Figure 8.**
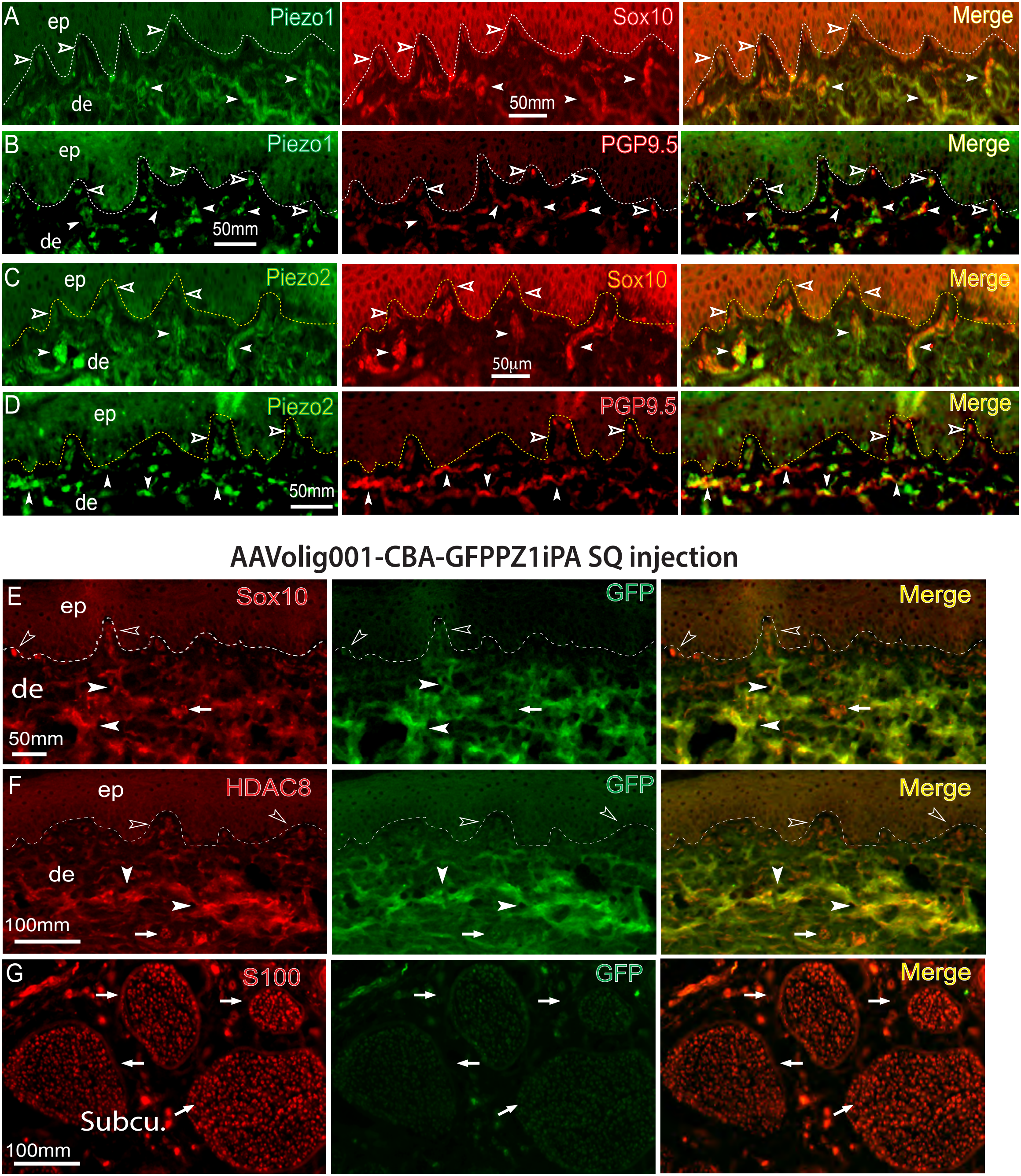
IHC of PZ1/2 expression in skin and SQ injection of AAVolig001-PZ1iPA in vivo transduction. (**A-D**) Representative IHC montage images show PIEZO1 and PIEZO2 immunopositivity in naïve adult rat (male) hindpaw glabrous skin sections. PIEZO1 (**A**, **B**, green) and PIEZO2 (**C**, **D**, green) are co-immunostained with Sox10 (nSC marker, red) (**A, C**) and PGP9.5 (nerve fiber marker, red, **B**, **D**), showing colocalization in merged images. Scale bars: 50 µm for all. Empty arrowheads point to Meissner’s corpuscles, and filled arrowheads point to the putative subepidermal nSC network. (**E-F**) Representative IHC montage images show GFP immunopositivity in adult rat hindpaw glabrous skin sections, co-labeled with Sox10, HDAC8, and S100, showing colocalization in the merged images, 2-3 weeks after SQ injection of AAVolig001-GFPPZ1iPA. Scale bars: E, 50 µm; and F-G: 100 µm. Dermis (de) and epidermis (ep), demarcated by dashed lines. Antibodies (Ab): Rabbit PPIEZ1 Ab, 1:200 (Alomone, APC087); Rabbit PIEZO2 Ab, 1:200 (Prosci, Cat# 8613); mouse Sox10 Ab, 1:400 (Santa Cruz Biotech, SCB sc365692); and mouse PGP9.5 Ab, 1:400 (SCB sc271639).

**Figure 9.**
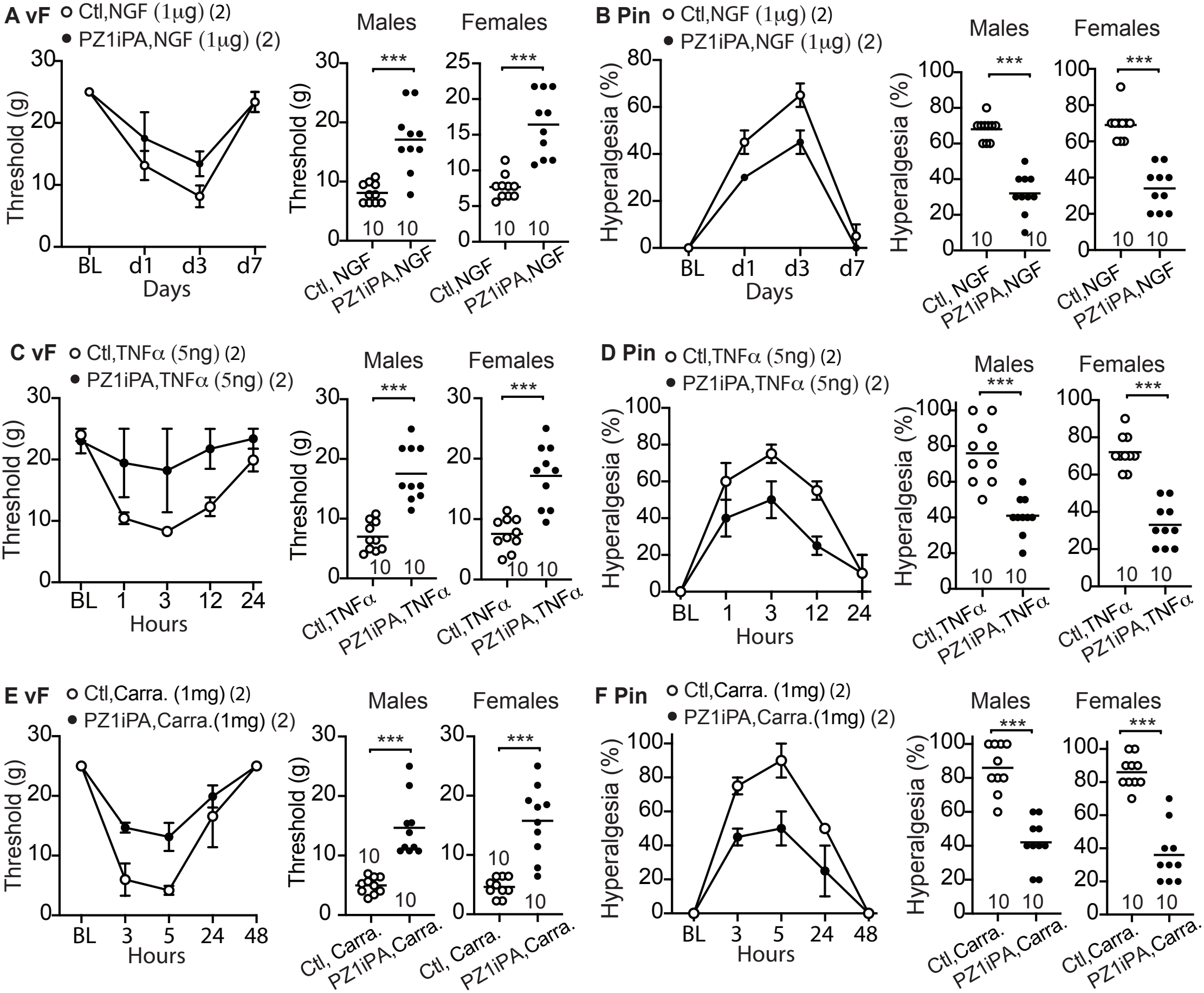
Pre-injection (SQ) of AAVolig001-PZ1iPA attenuates mechanical pain hypersensitivity induced by intraplantar TNFα, NGF, and Carrageenan. Rats were injected with AAVolig001-PZ1iPA or control vector (Ctl) into hindpaw glabrous skin (SQ) 2-6 weeks before tests. (**A**, **B**) Time course (n=2) and 3-day (peak response) single time point tests (males=10 and females=10, as indicated) of non-noxious (**A**, vF) and noxious (**B**, Pin) mechanical responses after intraplantar injection of NGF (5ng). (**C**, **D**) Time course (n=2) and 5-hour (peak response) single time point tests (males=10 and females=10, as indicated) of non-noxious (**C**, vF) and noxious (**D**, Pin) mechanical responses after intraplantar injection of TNFα (1μg). (**E**, **F**) Time course (n=2) and 5-hour single (peak response) time point tests (males=10 and females=10, as indicated) of non-noxious (**E**, vF) and noxious (**F**, Pin) mechanical responses after intraplantar injection of Carrageenan (1mg). *** denotes p<0.001, two-tailed and unpaired Student’s t-test for vF and U test for Pin.

## Discussion

Schwann cells co-express highly functional PIEZO1/2 channels that are important and synergistic for PNS development and normal PNS mechanosensation. PIEZO1/2 undergo significant upregulation and sensitization in painful neuropathies, acting as critical molecular drivers of mechanical painful hypersensitivity.^4,38^ This supports the therapeutic feasibility of targeting Schwann cell PIEZO1/2 to desensitize painful mechanosensation. The new findings of this study include 1) Identification of dual PIEZO1/2 inhibitory peptide aptamers (PZ1iPA and PZ2iPA) derived from PIEZO1/2 proteins that potently dual-block PIEZO1/2 channel function, 2) Sciatic nerve delivery of the Schwann cell-tropic AAVolig001-PZ1iPA induces functional dual block of PIEZO1/2 in mSCs and nmSCs and mitigates mechanical pain hypersensitivity following peripheral nerve injury while sparing cold hypersensitivity, and 3) selective dual-block of PIEZO1/2 channels in subepidermal nSCs by SQ injection of AAVolig001-PZ1iPA attenuates mechanical pain hypersensitivity induced by intraplantar TNFα, NGF, and carrageenan. These results validate the crucial roles of Schwann cell PIEZO1/2 channels in peripheral mechanobiology and suggest that a functional dual-block of Schwann cell PIEZO1/2 is an effective approach to desensitizing mechanical pain hypersensitivity in pain conditions involving hyper-mechanosensation. In particular, the successful analgesic outcome of targeting nSCs-PIEZO1/2 via SQ injection of AAVolig001-PZ1iPA provides a clinically viable approach to nSC-targeted pain therapy. The advantage of functional PIEZO1/2 blockade is that, unlike PIEZO1/2 deletion strategies that irreversibly reduce PIEZO1/2 protein production and can be problematic,^4,38^ AAV-mediated PZ1iPA expression provides sustained, restricted functional blockade of PIEZO1/2 without abrogating protein expression, enabling precise, specific functional interference.

PIEZO1/2 channels open in response to diverse mechanical forces, and modulation of their in-cell inactivation properties is multifaceted and varies not only by intrinsic structural properties of the channels but is also heavily regulated by endogenous factors such as cell-specific accessory/auxiliary modulators, allowing different cells to encode distinct sensory modalities using a conserved mechanotransduction channel architecture.^9,18,20,39^ Inactivation, defined as reduced channel open probability during sustained mechanical stimulation (presumably due to a conformational change into an inactivated state), is a key mechanism for physiologically regulating PIEZO channels, as evidenced by multiple PIEZO1/2 disease-causing point mutations.^20^ PIEZO1/2 mechanotransduction relies on auxiliary interacting proteins and lipids that tune channel sensitivity, kinetics, and spatial activation/inactivation. Many functionally important residues are clustered at the intracellular C-terminus near the PIEZO pores.^40,41^ The PZ1/2iPA aa sequences cover regions of PIEZOs that serve as binding sites for regulatory proteins such as E-cadherin in coordinating cellular mechanotransduction and maintaining tissue structure,^42^ sarcoplasmic/endoplasmic reticulum calcium ATPase (SERCA2) acting as a negative regulator of PIEZO1/2 channel activity,^43^ transmembrane protein 150C (Tentonin3) acting as a functional positive modulator of PIEZO2 MA-I_PZ_ channels,^44^ and PTAPs (MyoD family inhibitor domain-containing proteins MDFIC, MDFI, MDFIC2) ^9,18^ modulating MA-IPZ inactivation. These studies highlight the polybasic PZ1/2iPA sequences near the pore regions of PIEZO1/2 proteins as a structural hub for tuning PIEZO1/2 function. A new study reports that the intracellular PIEZO1 wedge domain binds the PZ1iPA sequences, which controls channel inactivation via a ‘ball-and-chain’ autoinhibition-like mechanism.^45^ PIEZO1 inactivation mechanisms are complex and are influenced by both intrinsic structural properties of the channel and extrinsic factors, such as voltage, temperature, lipid composition, and protein–protein interactions.^20^ STOML3 sensitizes PIEZO2-MDFIC2 complexes.^18^ Ever-increasing new findings are expected to improve our understanding of PIEZO1/2 gating^39,46^

Lipids located near the pores of PIEZO1/2 channels are critical for PIEZO properties.^24,47^ PIP₂ interacts with positively charged (basic) amino acid residues near the channel pore module and activation gate. These interactions keep the gate in a conformation that is primed to open when mechanical force (membrane tension) is applied. Polybasic PZ1/2iPA peptides, derived from the basic peptide sequence (lysine and arginine residues) located at or near the pore-lining helix that forms critical polybasic motifs, are highly conserved, naturally lipidated disordered helices.^23,48^ These basic aa clusters interact electrostatically with anionic PIPs (PS and PA) at the local membrane with high affinity, governing channel gating, voltage-dependent inactivation, and functional sensitivity.^17^ Our experimental data show that sequence-conserved PZ1/2iPA potently block MA-I_PZ1/2_ activation and inactivation across multiple PIEZO1/2 co-expression cell types. Our peptide-lipid binding assay, combined with site-directed mutagenesis and patch-clamp MA-I_PZ_ recordings, shows that PZ1/2iPA polybasic peptides act as critical electrostatic sensors that specifically bind PIP (PA and PS) lipids, facilitating PZ1/2iPA binding to full-length PIEZO1/2 proteins to regulate channel mechanosensitivity.^23^ This effect resembles TRPV1 activation, which rapidly and robustly inhibits PIEZO1/2 channel activity by depleting or sequestering local PIPs.^49^ Synthetic polybasic peptides mimic intracellular protein domains to manipulate the local lipid microenvironment, specifically by sequestering or depleting phosphatidylinositol 4,5-bisphosphate (PIP₂) near the pore region of channels.^50,51^ Inhibition of MA-I_PZ_ by overexpressing non-lipidated PZ1/2iPA peptides in cell-based systems and via AAV-mediated transduction is posited to reflect rapid and robust sequestration or depletion of PIPs (PA and PS) in the PIEZO1/2 pore region by Pz1/2iPA, thereby dampening the channel’s mechanical sensitivity. This postulation remains to be tested in future experiments. PZ1/2iPA peptides selectively block PIEZO1/2, suggesting that PIPs (PA and PS) anchor the lipidated PZ1/2iPA to the membrane via specific lipid-binding domains, whereas the precise amino acid sequences of PZ1/2iPA dictate their structural fit for specific binding to endogenous PIEZO1/2.^28,52,53^ The detailed mechanisms underlying possible amino acid-level interactions between PIEZO1/2 and PIPs (and PA and PS) would require further investigation and structural characterization, which are beyond the scope of this work.

Nociceptive Schwann cells (nSCs) are a recently defined subset of specialized nmSCs located at the epidermis-dermis border, wrapping and protecting terminal C-fibers (primarily) and Aδ-fibers (to a lesser extent), and acting as novel intermediaries in pain perception.^31,54^ The nSCs sense mechanical nociception and play a crucial role in initiating and transmitting mechanical nociceptive signals.^55^ Mechanical sensitization of sensory terminal fibers, particularly in cutaneous nerve-ending nociceptors, drives painful hypersensitivity during nerve injury and inflammation.^56,57^ Inhibiting terminal fiber hyperexcitability specifically in peripheral small-diameter C-fibers would be an efficient way to reduce chronic neuropathic pain, allodynia, and inflammatory hyperalgesia.^58,59^ Because nSCs inherently sense mechanical stimuli and play a critical role in sensing and transmitting mechanical pain signals,^31,54^ it is reasonable to propose that PIEZO1/2 channels are a key molecular hub through which subepidermal nSCs detect peripheral mechanosensation. The nSCs just below the skin surface are easily accessible to therapeutic agents. However, there is currently no established therapeutic method explicitly designed to target nociceptive nSCs. Our experimental results confirm that selective blockade of nSCs-PIEZO1/2 via subcutaneous delivery of SC-tropic AAVolig001-encoded PZ1iPA effectively desensitizes intraplantar NGF-, TNFα-, and carrageenan-induced mechanical pain behaviors. These nSCs may represent an exciting therapeutic target, and targeted dual blockade of subepidermal nSCs-PIEZO1/2 has strong potential to desensitize nSCs to harmful mechanical stimuli. Optogenetic studies have shown that activating nSCs induces pain, whereas blocking them reduces the transmission of painful stimuli.^54^ Our results may open a new avenue for understanding and treating pain with hypersensitized touch perception. It is expected that the pain conditions suitable for an AAV-mediated dual block of cutaneous nSC-PIEZO1/2 include peripheral neuropathic pain presenting with severe mechanical hypersensitivity, such as traumatic peripheral nerve injury and chemotherapy-induced peripheral neuropathy (CIPN).

Overall, this study provides additional evidence for a critical role of Schwann cell PIEZO1/2 in peripheral mechanobiology. We acknowledge several limitations that warrant further investigation. Nociceptive SCs sense and transmit nociceptive signals; thus, whether AAVolig001-mediated selective block of nSCs-PZ1/2 attenuates terminal fiber hyperexcitability needs to be verified. Additionally, long-term toxicity and AAV immunogenicity after in vivo administration have not yet been systematically evaluated. Future translational development will require a comprehensive evaluation of systemic biodistribution, in vivo pharmacology, and tissue toxicity, including long-term therapeutic efficacy and feasibility of repeated dosing with AAVolig001-PZ1iPA for cutaneous inhibition of nSCs.

## Materials and methods

### Sex as a biological variable

Because sex differences exist in experimental and clinical pain and in responsiveness to interventions^60^, this study examined pain hypersensitivity after and pain reversal responses to treatment in both male and female rats. All Materials and Methods are presented in the Supplemental Methods

### Statistics

Statistical analysis was performed using GraphPad PRISM 9 (GraphPad Software, San Diego, CA). The number of biological replicates (*e.g.*, animals, cells, and immunoblot samples) is provided in the corresponding figures and legends. No data points were excluded. Mechanical allodynia (vF), hyperalgesia (Pin), cold changes after sciatic nerve injection were compared with the pre-injection baseline (BL) using repeated-measures two-way ANOVA with Tukey *post hoc* for vF, and Friedman’s tests with Dunn *post hoc* for Pin and cold. Results are reported as mean and standard error of the mean (SEM). Differences were considered significant at *p*<0.05.

### Study approval

All animal experiments were performed with the approval of the Medical College of Wisconsin Institutional Animal Care and Use Committee (AUA00007371) in accordance with the National Institutes of Health Guidelines for the Care and Use of Laboratory Animals. The use of AAV was approved by the Medical College of Wisconsin Institutional Biosafety Committee, with approval numbers IBC20140322 and IBC20220103.

## Author contributions

HY designed the study and secured funding. Hongwei Yu and SMS wrote the manuscript. Hongwei Yu, JC, and Hu Yang reviewed and revised the manuscript. SMS, BIZ, LQ, XLW, DMC, SKH, FF, and HY performed experiments, analyzed data, and organized all figures. All authors approved the final version.

## Data availability

The raw data, analytic methods, and study materials are described in full in the Supplemental Methods. Values for all data points in graphs in the manuscript and supplemental materials are reported in the <u>Supporting Value Data</u> XLS file. All gel data and immunoblots in this study are reported in <u>the Full unedited Gel and Western Images</u> PDF file with full annotations. Data for the manuscript and supplemental materials, including plasmid nucleotide sequences (text) of pAAV-CBA-GFP-PZ1/2iPAs, with annotations of key components of the constructs, will be deposited in Dataverse and made available to the research community after the manuscript is accepted for publication.

## Acknowledgments

This research was supported by grants from the NIH (R33NS116203, R21NS138704-01, and R21NS137014-01) (HY); 2021 (Catalyst) and 2023 (Transformational) awards from the Dr. Ralph and Marian Falk Medical Research Trust, Bank of America, Private Bank (HY); the MCW Therapeutic Accelerator Program (2022) (HY); the 2022 and 2023 Advancing a Healthier Wisconsin Endowment Project (5520680 and 5520739) (HY); and 2025 MCW Anesthesiology Seed Funding (SMS). The authors thank Dr. Kevin Boggs, Director of Technology Development at MCW, for overseeing IP protection of PZ1/2iPAs.

## MATERIALS AND METHODS

### Animals

Adult male and female Sprague Dawley (SD) rats weighing 100-125g body weight (Charles River Laboratories, Wilmington, MA) were used. All animal experiments were performed with the approval of the Medical College of Wisconsin Institutional Animal Care and Use Committee (AUA00007371) in accordance with the National Institutes of Health Guidelines for the Care and Use of Laboratory Animals. Animals were housed individually in a room maintained at a constant temperature (22±0.5°C) and relative humidity (60±15%), with an alternating 12h light-dark cycle, and had access to water and food ad libitum throughout the experiment. All efforts were made to minimize suffering, and all survival surgeries were completed in a sterile environment under a surgical microscope in animals anesthetized with isoflurane (2–5%). For tissue harvest euthanasia, animals were deeply anesthetized with isoflurane followed by decapitation with a well-maintained guillotine. The estimated number of animals needed was derived from our previous experience with similar experiments,^12^ and a power analysis was not performed. The number of rats used was detailed in the relevant sections or figure legends for each experiment. The use of AAV and human cells was approved by the Medical College of Wisconsin Institutional Biosafety Committee under approval numbers IBC20140322 and IBC20220103.

### Computational (in silico) designs

The human full-length PIEZO1/2 aa sequences were retrieved from the UniProt knowledgebase (UniProt KB release 2018_11). PIEZO1/2 protein TM domains and intracellular termini and loops were predicted by Phobius (https://www.ebi.ac.uk/Tools/pfa/phobius/).^61^ PIEZO1/2 protein IDRs were predicted by analyzing the full-length PIEZO1/2 sequences using DEPICTER (DisorderEd PredictIon CenTER, http://biomine.cs.vcu.edu/servers/DEPICTER/).^14^ Potentially functional peptides within the IDRs were further analyzed by SLiMPrints (http://bioware.ucd.ie/slimprints.html), which predicts short linear motifs (SLiMs) based on strongly conserved SLiMs within IDRs.^62^ MacVector ClustalW (MacVector, Apex, NC) was used for vector designs and sequence alignments.

### Molecular cloning and AAV constructs

#### AAV constructs

The plasmids pAAV-CBA-GFP-PZ1/2iPAs encode the GFP-PZ1/2iPAs fusion protein downstream of a chimeric intron for enhancing transcription, driven by a hybrid CMV enhancer/chicken β-actin (CBA) promoter, and an mRNA-stabilizing Woodchuck Posttranscriptional Regulatory Element (WPRE) sequence was inserted downstream of the stop codon of GFP-PZ1/2iPAs and upstream of human growth hormone poly A signals. Plasmids were subsequently used in transfection experiments and in AAV vector generation. AAVs were packaged by Schwann cell-tropic serotype olig001 to generate AAVolig001-GFP-PZ1iPA (referred to as AAVolig001-PZ1iPA) and AAVolig001-GFP-PZpep4 (AAV control) for in vivo injection. AAV vectors were produced and purified in our laboratory by previously established methods.^63^ The titers (GC/mL) of AAVolig001-PZ1iPA and AAV control were 2.45×10^13^ and 2.64×10^13^, respectively. The same batches of AAVs were used in all in vivo experiments.

#### Site-directed mutagenesis

Alanine substitution for lysine on pAAV-CBA-GFP-PZ1iPA to generate PZ1iPA^mut^ was made using the QuikChange mutagenesis method (Stratagene). All constructs were verified by DNA sequencing before use.

### Cell culture and transfection

This study used N2A cells, HELA cells, human MCC13 Merkel cells (Millipore Sigma, Cat#: 10092302), human chondrocytes (Millipore Sigma, Cat#: SCC042), human synoviocytes (Millipore Sigma, Cat#:408-05A), and human Schwann cells (iXCells, Cat#:10HU-188). Rat primary Schwann cells (SCs) were isolated from rat sciatic nerve as previously described.^2^ Briefly, SCs were purified by digesting with 0.25% trypsin (Sigma-Aldrich) for a short time (10–20 s) to obtain > 80% pure SCs, as determined by immunocytochemistry (ICC) with S100. All cells were cultured using a standard protocol with Dulbecco’s modified Eagle’s medium (DMEM) supplemented with 10% FBS and antibiotics (ThermoFisher) and were grown at 37°C and 5% CO2 in a humidified incubator. We used a standard PEI40 protocol for transfection, as described previously.^3,13,28^

### Microfluorimetric Ca^2+^ imaging

Intracellular calcium (Ca_i_^2+^) was determined using Fura2-based microfluorimetry and image analysis, as previously described.^64^ Cells were imaged to monitor Ca_i_^2+^ responses to Yoda1 perfusion (1 min), and the total DMSO concentration was kept at or below 1% for all tested Yoda1 concentrations. Ca_i_^2+^ was evaluated as the ratio of emission in response to excitation at 340 and 380 nm, expressed as the 340/380 nm fluorescence emission ratio (R_340/380_), which is directly correlated with the amount of Ca_i_^2+^.^65^ A ≥30% increase in R_340/380_ from baseline after superfusion with Yoda1 was considered a positive response in all recorded cells.^2,66^

### Whole-cell patch clamp recording of PIEZO currents

Mechanically activated (MA) PIEZO/2 currents (MA-I_PZ_) were recorded using the conventional whole-cell patch-clamp configuration, as described previously,^3^ with an Axopatch 700B amplifier and P-Clamp 10 software (Axon Instruments, Sunnyvale, CA, USA). Patch pipettes had resistances of 2-3MΩ when filled with an internal solution, composed of (mM): 133 CsCl, 4 MgATP, 10 HEPES, 5 EGTA, 1 CaCl_2_, 1 MgCl_2_, 0.4 Na_2_GTP adjusted to pH 7.3 with CsOH. The extracellular solution consisted of (in mM):143 NaCl, 5.4 KCl, 0.33 NaH_2_PO_4_, 0.5 MgCl_2_, 5 HEPES, 1.8 CaCl_2_, and 11 glucose (pH 7.4 adjusted with NaOH). All experiments were performed at room temperature. The evoked whole-cell currents were recorded at a sampling frequency of 200 kHz and filtered with a 2.9 kHz low-pass filter. Inward MA currents stimulated during whole-cell recordings were recorded at a holding potential of −80 mV. Step indentations were applied using a fire-polished glass pipette (tip diameter 2-4 μm), positioned at an angle of approximately 80° to the surface of the cell being recorded. The pipette was controlled by a piezo controller and amplifier (NV 40/1, piezo system, Jena, Germany). The probe had a velocity of 0.7 μm.ms^-1^ during the ramp segment of the command for forward motion. A series of mechanical steps in 0.5 μm increments was applied every 10 s until patch rupture, and each stimulus was applied for 200ms.

### Animal pain model and behavior testing

*Common peroneal nerve injury (CPNI).* Animals were anesthetized with isoflurane at 4% for induction and 2% for maintenance. Under anesthesia, the right sciatic nerve was exposed under aseptic surgical conditions by blunt dissection of the femoral biceps muscle. The sciatic nerve and its three branches (sural, common peroneal, and tibial nerves) were isolated. CPNI surgery was performed as previously described.^12^ Briefly, after exposure of the sciatic nerve and its three branches, the CPN was tightly ligated and transected distal to the ligation (leaving the tibial and sural nerves intact). The overlying muscle and skin were then sutured.

*Subcutaneous (SQ) injection of NGF, TNFα, and Carrageenan*.^33,67,68^ β subunit of NGF (β-NGF, Sigma-Aldrich, Cat#: N2513) was reconstituted in sterile PBS at 4μg/100μL. Recombinant rat TNFα (ThermoFisher, TF, Cat#: 400-14) was stored as a stock of 100 ng/μl at −80°C, diluted at the start of the experiment in 0.1% BSA in 0.9% sodium chloride, and stored on ice until used. 1% to 3% w/v solution of carrageenan (a sulfated polysaccharide derived from red seaweed, Sigma-Aldrich, Cat#: C1013) was dissolved in sterile physiological saline. For SQ injection (NGF 5ng, TNFα 1 μg, and carrageenan 1 mg) in rat hindpaw glabrous skin: Sterilize the skin surface with 70% isopropyl alcohol. Hold the needle bevel up and parallel to the sole of the foot. Gently advance the needle (using an insulin syringe) 2–3 mm into the subcutaneous (subepidermal) tissue layers. Smoothly withdraw the needle. Apply light pressure with a sterile gauze pad if any minor bleeding occurs. Return the animal to its home cage.

#### Sensory behavioral evaluation

Behavioral tests were conducted between 9:00 AM and 12:00 PM. Animals were habituated in individual test compartments for at least one hour before each test. Behavior tests were carried out as previously described ^69^ and were performed by personnel blind to treatments. The stimuli were placed in the tibial nerve territory to measure changes secondary to the loss of CPN functional territory resulting from CPNI.^12,70,71^

1. *Mild mechanical stimulation (von Frey, vF)*. The withdrawal threshold was determined using calibrated monofilaments (Patterson Medical, Bolingbrook, Illinois) with forces of 0.3, 0.5, 0.8, 1.0, 2.8, 5, 9, 14, and 24g, applied in an up-down fashion to calculate the 50% withdrawal threshold.^72^ Beginning with the 2.8g filament, filaments were applied to the plantar skin with just enough force to bend the fiber and held for 1 s. If a response was observed, the next smaller filament was applied; if no response was observed, the next larger was applied until a reversal occurred, defined as a withdrawal after a previous lack of withdrawal, or vice versa. Following a reversal event, four additional stimulations were performed using the same pattern. The forces of the filaments before and after the reversal, and the four filaments applied after the reversal, were used to calculate the von Frey threshold. Rats not responding to any filament were assigned a score of 25g.
2. *Noxious mechanical stimulation (Pin)*. A point of 22g spinal anesthesia needle was gently applied 5 times to the plantar surface of the hindpaw with enough force to indent but not puncture the skin. The five applications were separated by at least 10s and repeated after 2 min, for a total of 10 touches. For each application, this evokes either a simple withdrawal response with immediate return of the foot to the cage floor or a response characterized by sustained elevation with grooming (e.g., licking or chewing the toes) and possibly shaking, lasting at least 1 s. This latter behavior was referred to as hyperalgesia behavior. This hyperalgesia response has been associated specifically with an aversive experience.^73^
3. *Cooling stimulation (cold)*. Acetone was expelled from a syringe attached to PE220 tubing to form a meniscus that was touched to the plantar surface of the hind paw, so the drop spread out on the plantar surface without the tubing contacting the skin. Each hind paw was tested 3 times in alternating fashion. Any withdrawal was considered a positive response.

### In vivo AAV delivery into sciatic nerve

For sciatic nerve injection, AAV was injected into the sciatic nerve using a microprocessor-controlled injector (Nanoliter 2000, World Precision Instruments, Sarasota, FL, USA).^69^ Briefly, after appropriate anesthesia was obtained by inhalation of 2% isoflurane, the right sciatic nerve was exposed through a lateral incision of the middle thigh and division of the superficial fascia and muscle, and the sciatic nerve was exposed at a point proximal to the bifurcation. Rats will receive a sciatic nerve injection of AAVs (AAVolig001-CBA-GFPPZ1iPA and control vector) at a dose of 2×10^11 GC (20 μL) containing 0.1% Fast Green (0.1 μL) in the viral vector solution to visualize the injected solution. AAV was injected directly into the subepineural space (beneath the clear fascia surrounding the nerve but outside the perineurium) with a pulled glass capillary tip (40–60μm diameter) inserted into the sciatic nerve (∼10 mm) forming an angle with the longitudinal axis of the sciatic nerve over a 5-min period using a microprocessor-controlled injection system employing direct piston displacement mounted on a micromanipulator.^12^ Removal of the glass pipette was delayed for an additional 5 min to minimize injectate extrusion. Following injection and closure of the overlying muscle and skin, the animals were returned to their housing, where they remained for the duration of the designed experiments.

### Tissue harvest

The rats were ∼4 months old when tissues were harvested. After transcardial perfusion with cold 100μL PBS, sciatic nerve segments proximal to the sciatic bifurcation and terminal branches, DRG, and glabrous hindpaw skin were dissected and fixed in Richard-Allan Scientific™ Buffered Zinc Formalin (ThermoFisher, Rockford, IL) overnight, followed by processing for paraffin embedding.

#### Immunohistochemistry (IHC)

IHC on tissue sections was performed according to standard procedures.^74^ Non-specific binding was reduced by incubating the sections for 30 min with a solution of 5% BSA in PBS plus 0.05% Tween20 (PBST). Tissue sections were immunolabeled with the selected primary antibodies: mouse PIEZO1 (1:200, Novus, NBP2-75617), rabbit PIEZO2 (1:200, Prosci/8613), mouse GFP (1:1000, Santa Cruz Biotech. SCB, sc-9996), rabbit GFP (1:1000, Cell Signaling, CS, 2555S), rabbit p75NTR (1:400, CS, 8238), rabbit MPZ (1:1000, CS, 57518s), mouse S100 (1:1000, Invitrogen, TF/MA5-12969), rabbit S100 (1:1000, CS, 13018), mouse Sox10 (1:200, SCB, sc365692), rabbit Sox10 (1:200, CS, 89356), mouse HDAC8 (1:200, SCB, sc374180), mouse PGP9.5 (1:200, SCB, sc374180), and mouse NF200 (1:1000, Sigma-Aldrich, N5389) in a humid atmosphere overnight at 4°C. The fluorophore-conjugated (Alexa 488 or Alexa 594, 1:2000) secondary antibodies (Jackson ImmunoResearch, West Grove, PA) were used to reveal immune complexes. The immunostaining was examined, and images were captured using a Nikon TE2000-S fluorescence microscope (El Segundo, CA) with filters suitable for selectively detecting the green and red fluorescence using a QuantiFire digital camera (Optronics, Ontario, NY). NIH ImageJ software (http://rsbweb.nih.gov/ij/) was used for analysis. For double-label colocalization, images from the same specimen but showing different antigen signals were overlaid by digitally merging the captured images.

##### Immunoblots

Immunoblots were performed as described previously.^13^ In brief, cell lysates were prepared and extracted using 1x Radioimmunoprecipitation assay (RIPA) buffer (ice-cold buffer (20 mm Tris-HCl pH 7.4, 150 mm NaCl, 1% Nonidet P-40, 1% sodium deoxycholate, and 0.1% SDS, with 0.1% Triton X100 and protease inhibitor cocktail) and rotated at 4°C for 1 hour before the supernatant was extracted by centrifugation at 12,000g at 4°C for 5 minutes. Protein concentration was determined using a Pierce detergent-compatible formulation based on the bicinchoninic acid (BCA) kit (ThermoFisher). Equivalent protein samples (20∼40μg protein of cell lysates) were size-separated using 10% or 4% to 20% SDS-PAGE gels (Bio-Rad), transferred to Immun-Blot PVDF membranes (Bio-Rad), and blocked for 1 hour in 5% skim milk. The transferred PVDF membranes were subsequently incubated overnight at 4°C with appropriate antibodies. Antibodies: mouse PIEZO1 (1:800, Novus, NBP2-75617), rabbit PIEZO2 (1:800, Prosci/8613), rabbit MDFIC (1:800, Proteintech 31740-1-AP), rabbit MDFI (1:800, TF, PA5-101683), and mouse GAPDH (1:5000, Sigma-Aldrich, SAB1403850). Immunoreactive proteins were detected by Pierce enhanced chemiluminescence (ThermoFisher) on a ChemiDoc Imaging system (Bio-Rad) after incubation for 1 hr with HRP-conjugated secondary antibodies (1:5000, Bio-Rad).

### GFP affinity pull-down, silver staining, and PIP strip assay

#### GFP affinity pull-down

This was performed using ChromoTek GFP-Trap kit. Briefly, HELA cells were transiently transfected to express GFP, GFPPZ1/2iPAs, and GFPPZ1iPA^mut^. After 48 h, cells were lysed with ice-cold nondenaturing lysis buffer containing (in mM): 10 Tris/Cl pH 7.5, 150 NaCl, 0.5 EDTA, with 0.5 % Nonidet P40 substitute (a non-ionic and non-denaturing detergent), and protease inhibitor cocktail. The extracted cell lysates were diluted with 300 μL of dilution buffer containing (in mM) 10 Tris/Cl pH 7.5, 150 NaCl, 0.5 EDTA. For GFP-affinity pulldown, GFP-Trap Agarose Beads were equilibrated by adding 25 μL to 1.5 mL reaction tube with 500 μL of dilution buffer, cell lysates (2.5 mg total protein per sample) were incubated with GFP-Trap agarose by tube rotated end-over-end overnight at 4°C, followed by precipitation of beads by centrifugation at 12,000g.

#### Silver stain, PIP strip assay, and immunoblot

The extracted cell lysates (input) and GFP-affinity pulldown beads (pulldown) were size-separated on a 4-20% SDS-PAGE gel, followed by immunoblots and silver stain on an additional SDS-PAGE gel using a Pierce silver stain kit (ThermoFisher). HELA cells transfected with GFP, GFPPZ1PA, GFPPZ1PA, and GFPPZ1IPA^mut^ were prepared for cell lysate using a denaturing RIPA buffer containing (in mM): 10 Tris-HCl pH 7.5, 150 NaCl, 0.5 EDTA, with 0.1% SDS, 1% Triton X100, 1% deoxycholate, and protease inhibitor cocktail. PIP strip assay (Echelon Biosciences, Salt Lake City, UT) was performed to analyze interactions between purified PZ1(2)iPAs from HELA cells and membrane lipids, compared to purified GFP from HELA as a control. In brief, PIP (phosphatidylinositol phosphate) strip membranes were blocked in 3% (w/v) fatty acid-free BSA (Sigma-Aldrich) in TBST (50 mM Tris-HCl, pH 7.5, 150 mM NaCl, and 0.1% Tween 20) for 1 h. The membranes were then incubated in the same solution with the purified products (equal 1.5 μg/mL) overnight at 4°C with gentle agitation. The membranes were washed 3 times over 30 min in fatty acid-free BSA-TBST. The membranes were incubated for 1h with 1:2000 dilution of HRP-conjugated anti-GFP monoclonal antibody (Proteintech, HRP66002) at room temperature, then washed 6 times over 1 h in TBST, and the protein that was bound to the membrane by interaction with phospholipids was detected by enhanced chemiluminescence on a ChemiDoc Imaging system. Annotation of PIP2 lipid spots: LPA, Lysophosphatidic acid; LPC, Lysophosphocholine; PtdIns, Phosphatidylinositol; PtdIns(3)P, Phosphatidylinositol (3) phosphate; PtdIns(4)P, Phosphatidylinositol (4) phosphate; PtdIns(5)P, Phosphatidylinositol (5) phosphate; PE Phosphatidylethanolamine; PC, Phosphatidylcholine; S1P, Sphingosine 1-Phosphate; PtdIns(3,4)P_2,_ Phosphatidylinositol (3,4) bisphosphate; PtdIns(3,5)P_2,_ Phosphatidylinositol (3,5) bisphosphate; PtdIns(4,5)P_2,_ Phosphatidylinositol (4,5) bisphosphate; PtdIns(3,4,5)P_3,_ Phosphatidylinositol (3,4,5) trisphosphate; PA, Phosphatidic acid; PS, Phosphatidylserine.

Immunoblots were performed to determine PZ1/2iPA interaction with endogenous full-length PIEZO1/2 in the Co-IP samples from HELA cells using specificity-verified PIEZO1/2 antibodies.

## Reference

1 Coste, B., Mathur, J., Schmidt, M., Earley, T. J., Ranade, S., Petrus, M. J., Dubin, A. E. & Patapoutian, A. Piezo1 and Piezo2 are essential components of distinct mechanically activated cation channels. Science 330, 55–60 (2010).PMC3062430

2 Shin, S. M., Itson-Zoske, B., Fan, F., Gani, U., Rahman, M., Hogan, Q. H. & Yu, H. Peripheral sensory neurons and non-neuronal cells express functional Piezo1 channels. Mol Pain 19, 17448069231174315 (2023).PMID37247618

3 Shin, S. M., Moehring, F., Itson-Zoske, B., Fan, F., Stucky, C. L., Hogan, Q. H. & Yu, H. Piezo2 mechanosensitive ion channel is located to sensory neurons and nonneuronal cells in rat peripheral sensory pathway: implications in pain. Pain 162, 2750–2768 (2021).PMC8526381

4 Acheta, J., Bhatia, U., Haley, J., Hong, J., Rich, K., Close, R., Bechler, M. E., Belin, S. & Poitelon, Y. Piezo channels contribute to the regulation of myelination in Schwann cells. Glia (2022).PMID35903933

5 Syeda, R., Florendo, M. N., Cox, C. D., Kefauver, J. M., Santos, J. S., Martinac, B. & Patapoutian, A. Piezo1 Channels Are Inherently Mechanosensitive. Cell Rep 17, 1739–1746 (2016).PMC5129625

6 Lee, W., Leddy, H. A., Chen, Y., Lee, S. H., Zelenski, N. A., McNulty, A. L., Wu, J., Beicker, K. N., Coles, J., Zauscher, S. et al. Synergy between Piezo1 and Piezo2 channels confers high-strain mechanosensitivity to articular cartilage. Proc Natl Acad Sci U S A 111, E5114–5122 (2014).PMC4250098

7 Ely, E. V., Lenz, K. L., Paradi, S. G., Ack, S., Behrmann, A., Dunivan, S., Braxton, L., Liedtke, W., Chen, Y., Collins, K. H. et al. Chondrocyte-specific knockout of Piezo1 and Piezo2 protects against post-traumatic osteoarthritis structural damage and pain in mice. Arthritis Res Ther 27, 152 (2025).PMC12275339

8 Bondos, S. E., Dunker, A. K. & Uversky, V. N. Intrinsically disordered proteins play diverse roles in cell signaling. Cell Commun Signal 20, 20 (2022).PMC8851865

9 Habib, A. M., Li, S., Zhang, C., Ji, M., Osorio, N., Penalba, V., Torres, J. M., Gossage, S. J., Rezai, M. A., Geard, A. F. et al. MDFIC2 is a PIEZO channel modulator that can alleviate mechanical allodynia associated with neuropathic pain. Proc Natl Acad Sci U S A 122, e2512426122 (2025).PMC12626003

10 Lin, Y. C., Guo, Y. R., Miyagi, A., Levring, J., MacKinnon, R. & Scheuring, S. Force-induced conformational changes in PIEZO1. Nature 573, 230–234 (2019).PMC7258172

11 Verkest, C., Schaefer, I., Nees, T. A., Wang, N., Jegelka, J. M., Taberner, F. J. & Lechner, S. G. Intrinsically disordered intracellular domains control key features of the mechanically-gated ion channel PIEZO2. Nat Commun 13, 1365 (2022).PMC8924262

12 Itson-Zoske, B., Gani, U., Mikesell, A., Qiu, C., Fan, F., Stucky, C. L., Hogan, Q. H., Shin, S. M. & Yu, H. Selective RNAi silencing of Schwann cell Piezo1 alleviates mechanical hypersensitization following peripheral nerve injury. Mol Ther Methods Clin Dev 33, 101433 (2025).PMC11910156

13 Shin, S. M., Lauzadis, J., Itson-Zoske, B., Cai, Y., Fan, F., Natarajan, G. K., Kwok, W. M., Puopolo, M., Hogan, Q. H. & Yu, H. Targeting intrinsically disordered regions facilitates discovery of calcium channels 3.2 inhibitory peptides for adeno-associated virus-mediated peripheral analgesia. Pain 163, 2466–2484 (2022).PMC9562599

14 Barik, A., Katuwawala, A., Hanson, J., Paliwal, K., Zhou, Y. & Kurgan, L. DEPICTER: Intrinsic Disorder and Disorder Function Prediction Server. J Mol Biol 432, 3379–3387 (2020).PMID: 31870849

15 Coste, B., Murthy, S. E., Mathur, J., Schmidt, M., Mechioukhi, Y., Delmas, P. & Patapoutian, A. Piezo1 ion channel pore properties are dictated by C-terminal region. Nat Commun 6, 7223 (2015).PMC4445471

16 Wijerathne, T. D., Chandrasekharan, A., Bhatt, A., Luo, Y. L. & Lacroix, J. J. Yoda molecules agonize PIEZO2. bioRxiv (2026).PMC13192943

17 Bavi D, Y. A., Gabriel Carmona-Rosas N, Rastegarpouyani N, Zhou Z, Kuck Lennart, Cox CD. Interacting partners regulate PIEZO channel force sensing. npj biological physics and mechanics 3, 10 (2026).

18 Zhou, Z., Dai, F., Cheng, D., Ma, X., Omidkhoda, S. F., Clarke, J., Zhang, H., Laden, M., Guo, Y., Li, J. V. et al. MDFIC2 is a sensory neuron-specific PIEZO channel auxiliary subunit. Proc Natl Acad Sci U S A 123, e2530071123 (2026).PMC13080014

19 Zhou, Z., Ma, X., Lin, Y., Cheng, D., Bavi, N., Secker, G. A., Li, J. V., Janbandhu, V., Sutton, D. L., Scott, H. S. et al. MyoD-family inhibitor proteins act as auxiliary subunits of Piezo channels. Science 381, 799–804 (2023).PMID: 37590348

20 Zhou, Z. & Martinac, B. Mechanisms of PIEZO Channel Inactivation. Int J Mol Sci 24 (2023).PMC10531961

21 Payne, S. H. The utility of protein and mRNA correlation. Trends Biochem Sci 40, 1–3 (2015).PMC4776753

22 Abu Ghanem, Y., Dorfman-Yahad, L., Hovav, H. C., Agbariya, L., Cohen, A., Yehuda, H. & Umschweif, G. Neurensin-2 is a negative regulator of CB1 receptor. Biochem Pharmacol 242, 117382 (2025).

23 Buyan, A., Cox, C. D., Barnoud, J., Li, J., Chan, H. S. M., Martinac, B., Marrink, S. J. & Corry, B. Piezo1 Forms Specific, Functionally Important Interactions with Phosphoinositides and Cholesterol. Biophys J 119, 1683–1697 (2020).PMC7642233

24 Lin, Y., Buyan, A. & Corry, B. Characterizing the lipid fingerprint of the mechanosensitive channel Piezo2. J Gen Physiol 154 (2022).PMC9532583

25 Fang, X. Z., Zhou, T., Xu, J. Q., Wang, Y. X., Sun, M. M., He, Y. J., Pan, S. W., Xiong, W., Peng, Z. K., Gao, X. H. et al. Structure, kinetic properties and biological function of mechanosensitive Piezo channels. Cell Biosci 11, 13 (2021).PMC7796548

26 Andolfo, I., Alper, S. L., De Franceschi, L., Auriemma, C., Russo, R., De Falco, L., Vallefuoco, F., Esposito, M. R., Vandorpe, D. H., Shmukler, B. E. et al. Multiple clinical forms of dehydrated hereditary stomatocytosis arise from mutations in PIEZO1. Blood 121, 3925–3935, S3921-3912 (2013).PMID: 23479567

27 Chong, J., De Vecchis, D., Hyman, A. J., Povstyan, O. V., Ludlow, M. J., Shi, J., Beech, D. J. & Kalli, A. C. Modeling of full-length Piezo1 suggests importance of the proximal N-terminus for dome structure. Biophys J 120, 1343–1356 (2021).PMC8105715

28 Shin, S. M., Itson-Zoske, B., Fan, F., Xiao, Y., Qiu, C., Cummins, T. R., Hogan, Q. H. & Yu, H. Peripherally targeted analgesia via AAV-mediated sensory neuron-specific inhibition of multiple pronociceptive sodium channels. J Clin Invest 134 (2024).PMC11213509

29 Mikesell, A. R., Isaeva, E., Schulte, M. L., Menzel, A. D., Sriram, A., Prahl, M. M., Shin, S. M., Sadler, K. E., Yu, H. & Stucky, C. L. Increased keratinocyte activity and PIEZO1 signaling contribute to paclitaxel-induced mechanical hypersensitivity. Sci Transl Med 16, eadn5629 (2024).PMID: 39661703

30 Zheng, W., Nikolaev, Y. A., Gracheva, E. O. & Bagriantsev, S. N. Piezo2 integrates mechanical and thermal cues in vertebrate mechanoreceptors. Proc Natl Acad Sci U S A 116, 17547–17555 (2019).PMC6717272

31 Abdo, H., Calvo-Enrique, L., Lopez, J. M., Song, J., Zhang, M. D., Usoskin, D., El Manira, A., Adameyko, I., Hjerling-Leffler, J. & Ernfors, P. Specialized cutaneous Schwann cells initiate pain sensation. Science 365, 695–699 (2019).PMID: 31416963

32 Zhang, S. X., Yang, J., Lou, Y., Xu, S. C., Guo, R. & Xu, Z. Z. Distinct Role of Specialized Cutaneous Schwann Cell Network in Acute and Chronic Pain Sensation. Neurosci Bull (2026).PMID: 41735747

33 Junger, H. & Sorkin, L. S. Nociceptive and inflammatory effects of subcutaneous TNFalpha. Pain 85, 145–151 (2000).PMID: 10692613

34 Obreja, O., Rukwied, R., Nagler, L., Schmidt, M., Schmelz, M. & Namer, B. Nerve growth factor locally sensitizes nociceptors in human skin. Pain 159, 416–426 (2018).PMID: 29140928

35 Hertzog, N., Duman, M., Bochud, M., Brugger-Verdon, V., Gerhards, M., Schon, F., Dorndecker, F., Meijer, D., Fledrich, R., Stassart, R. et al. Hypoxia-induced conversion of sensory Schwann cells into repair cells is regulated by HDAC8. Nat Commun 16, 515 (2025).PMID: 39779705

36 St-Jacques, B. & Ma, W. Peripheral prostaglandin E2 prolongs the sensitization of nociceptive dorsal root ganglion neurons possibly by facilitating the synthesis and anterograde axonal trafficking of EP4 receptors. Exp Neurol 261, 354–366 (2014).

37 Deising, S., Weinkauf, B., Blunk, J., Obreja, O., Schmelz, M. & Rukwied, R. NGF-evoked sensitization of muscle fascia nociceptors in humans. Pain 153, 1673–1679 (2012).

38 Suttinont, C., Maeno, K., Yano, M., Sato-Numata, K., Numata, T. & Tsutsumi, M. Role of Piezo2 in Schwann Cell Volume Regulation and Its Impact on Neurotrophic Release Regulation. Cell Physiol Biochem 58, 292–310 (2024).PMID: 38973197

39 Koster, A. K., Yarishkin, O., Dubin, A. E., Kefauver, J. M., Pak, R. A., Cravatt, B. F. & Patapoutian, A. Chemical mapping of the surface interactome of PIEZO1 identifies CADM1 as a modulator of channel inactivation. Proc Natl Acad Sci U S A 121, e2415934121 (2024).PMC11474052

40 Vero Li, J., C, D. C. & Martinac, B. The anchor domain is critical for Piezo1 channel mechanosensitivity. Channels (Austin) 15, 438–446 (2021).PMC8118467

41 Zheng, W., Gracheva, E. O. & Bagriantsev, S. N. A hydrophobic gate in the inner pore helix is the major determinant of inactivation in mechanosensitive Piezo channels. Elife 8 (2019).PMC6349400

42 Wang, J., Jiang, J., Yang, X., Zhou, G., Wang, L. & Xiao, B. Tethering Piezo channels to the actin cytoskeleton for mechanogating via the cadherin-beta-catenin mechanotransduction complex. Cell Rep 38, 110342 (2022).

43 Zhang, T., Chi, S., Jiang, F., Zhao, Q. & Xiao, B. A protein interaction mechanism for suppressing the mechanosensitive Piezo channels. Nat Commun 8, 1797 (2017).PMC5702604

44 Anderson, E. O., Schneider, E. R., Matson, J. D., Gracheva, E. O. & Bagriantsev, S. N. TMEM150C/Tentonin3 Is a Regulator of Mechano-gated Ion Channels. Cell Rep 23, 701–708 (2018).PMC5929159

45 Roettger, L., Zeitzschel, N., Gorzelanny, C., Verkest, C. & Lechner, S. G. State-dependent binding of the wedge domain controls inactivation of the mechanosensitive ion channel PIEZO1. Nat Commun 17 (2026).PMID: 42649207

46 Mulhall, E. M., Yarishkin, O., Hill, R. Z., Koster, A. K. & Patapoutian, A. The molecular basis of force selectivity by PIEZO2. Nature 653, 297–305 (2026).PMC13149025

47 Smith, K. A., Chuntharpursat-Bon, E., Povstyan, O. V., Debant, M., Kinsella, J. A., Revill, C., Fagnen, C., Shi, J., Foster, R., Beech, D. J. et al. Regulation of PIEZO1 channel force sensitivity by interblade handshaking. Sci Adv 11, eadt7046 (2025).PMC12164982

48 Buyan, A., Allender, D. W., Corry, B. & Schick, M. Lipid redistribution in the highly curved footprint of Piezo1. Biophys J 122, 1900–1913 (2023).PMC10257011

49 Borbiro, I., Badheka, D. & Rohacs, T. Activation of TRPV1 channels inhibits mechanosensitive Piezo channel activity by depleting membrane phosphoinositides. Sci Signal 8, ra15 (2015).PMC4527171

50 Golebiewska, U., Gambhir, A., Hangyas-Mihalyne, G., Zaitseva, I., Radler, J. & McLaughlin, S. Membrane-bound basic peptides sequester multivalent (PIP2), but not monovalent (PS), acidic lipids. Biophys J 91, 588–599 (2006).PMC1483118

51 Al-Mualem, Z. A., Chen, X., Shafieenezhad, A., Senning, E. N. & Baiz, C. R. Binding-induced lipid domains: Peptide-membrane interactions with PIP(2) and PS. Biophys J 123, 2001–2011 (2024).PMC11309973

52 London, N., Raveh, B., Movshovitz-Attias, D. & Schueler-Furman, O. Can self-inhibitory peptides be derived from the interfaces of globular protein-protein interactions? Proteins 78, 3140–3149 (2010).PMC2952690

53 Yang, C., Zhang, S., He, P., Wang, C., Huang, J. & Zhou, P. Self-binding peptides: folding or binding? J Chem Inf Model 55, 329–342 (2015).PMID: 30802465

54 Ojeda-Alonso, J., Calvo-Enrique, L., Paricio-Montesinos, R., Kumar, R., Zhang, M. D., Poulet, J. F. A., Ernfors, P. & Lewin, G. R. Sensory Schwann cells set perceptual thresholds for touch and selectively regulate mechanical nociception. Nat Commun 15, 898 (2024).PMC10847425

55 Rinwa, P., Calvo-Enrique, L., Zhang, M. D., Nyengaard, J. R., Karlsson, P. & Ernfors, P. Demise of nociceptive Schwann cells causes nerve retraction and pain hyperalgesia. Pain 162, 1816–1827 (2021).PMC8120683

56 Smith, A. K., O’Hara, C. L. & Stucky, C. L. Mechanical sensitization of cutaneous sensory fibers in the spared nerve injury mouse model. Mol Pain 9, 61 (2013).PMC3906996

57 Shim, B., Kim, D. W., Kim, B. H., Nam, T. S., Leem, J. W. & Chung, J. M. Mechanical and heat sensitization of cutaneous nociceptors in rats with experimental peripheral neuropathy. Neuroscience 132, 193–201 (2005).PMID: 15780478

58 Boshe, A. & Hoffman, R. S. Review of Peripheral Neuropathy. JAMA 335, 1273 (2026).PMID: 41247746

59 Walter, K. Peripheral Neuropathy. JAMA 336, 442 (2026).

60 Mogil, J. S. Sex differences in pain and pain inhibition: multiple explanations of a controversial phenomenon. Nat Rev Neurosci 13, 859–866 (2012).PMID: 23165262

61 Madeira, F., Park, Y. M., Lee, J., Buso, N., Gur, T., Madhusoodanan, N., Basutkar, P., Tivey, A. R. N., Potter, S. C., Finn, R. D. et al. The EMBL-EBI search and sequence analysis tools APIs in 2019. Nucleic Acids Res 47, W636–W641 (2019).PMC6602479

62 Davey, N. E., Cowan, J. L., Shields, D. C., Gibson, T. J., Coldwell, M. J. & Edwards, R. J. SLiMPrints: conservation-based discovery of functional motif fingerprints in intrinsically disordered protein regions. Nucleic Acids Res 40, 10628–10641 (2012).PMC3510515

63 Yu, H., Fischer, G., Ferhatovic, L., Fan, F., Light, A. R., Weihrauch, D., Sapunar, D., Nakai, H., Park, F. & Hogan, Q. H. Intraganglionic AAV6 results in efficient and long-term gene transfer to peripheral sensory nervous system in adult rats. PLoS One 8, e61266 (2013).PMC3628918

64 Shin, S. M., Itson-Zoske, B., Cai, Y., Qiu, C., Pan, B., Stucky, C. L., Hogan, Q. H. & Yu, H. Satellite glial cells in sensory ganglia express functional transient receptor potential ankyrin 1 that is sensitized in neuropathic and inflammatory pain. Mol Pain 16, 1744806920925425 (2020).PMC7268132

65 Gemes, G., Bangaru, M. L., Wu, H. E., Tang, Q., Weihrauch, D., Koopmeiners, A. S., Cruikshank, J. M., Kwok, W. M. & Hogan, Q. H. Store-operated Ca2+ entry in sensory neurons: functional role and the effect of painful nerve injury. J Neurosci 31, 3536–3549 (2011).PMC3565463

66 Mikesell, A. R., Isaeva, O., Moehring, F., Sadler, K. E., Menzel, A. D. & Stucky, C. L. Keratinocyte PIEZO1 modulates cutaneous mechanosensation. Elife 11 (2022).

67 Amann, R., Schuligoi, R., Herzeg, G. & Donnerer, J. Intraplantar injection of nerve growth factor into the rat hind paw: local edema and effects on thermal nociceptive threshold. Pain 64, 323–329 (1996).PMID8740610

68 Radhakrishnan, R., Moore, S. A. & Sluka, K. A. Unilateral carrageenan injection into muscle or joint induces chronic bilateral hyperalgesia in rats. Pain 104, 567–577 (2003).PMC2732018

69 Fischer, G., Kostic, S., Nakai, H., Park, F., Sapunar, D., Yu, H. & Hogan, Q. Direct injection into the dorsal root ganglion: technical, behavioral, and histological observations. J Neurosci Methods 199, 43–55 (2011).PMC3742008

70 Jeon, S. M., Pradeep, A., Chang, D., McDonough, L., Chen, Y., Latremoliere, A., Crawford, L. K. & Caterina, M. J. Skin Reinnervation by Collateral Sprouting Following Spared Nerve Injury in Mice. J Neurosci 44 (2024).PMC11007315

71 Lezak, B., Massel, D. H. & Varacallo, M. A. in StatPearls (2024).

72 Chaplan, S. R., Bach, F. W., Pogrel, J. W., Chung, J. M. & Yaksh, T. L. Quantitative assessment of tactile allodynia in the rat paw. Journal of neuroscience methods 53, 55–63 (1994).

73 Wu, H. E., Gemes, G., Zoga, V., Kawano, T. & Hogan, Q. H. Learned avoidance from noxious mechanical simulation but not threshold semmes weinstein filament stimulation after nerve injury in rats. J Pain 11, 280–286 (2010).PMID19945356

74 Yu, H., Fischer, G., Jia, G., Reiser, J., Park, F. & Hogan, Q. H. Lentiviral gene transfer into the dorsal root ganglion of adult rats. Mol Pain 7, 63 (2011).PMC3179738

