## Supplemental Figures for "Functional dual block of Schwann cell PIEZO1 and PIEZO2 desensitizes mechanical pain hypersensitivity"

### Supplementary data

#### SUPPLEMENTARY RESULTS

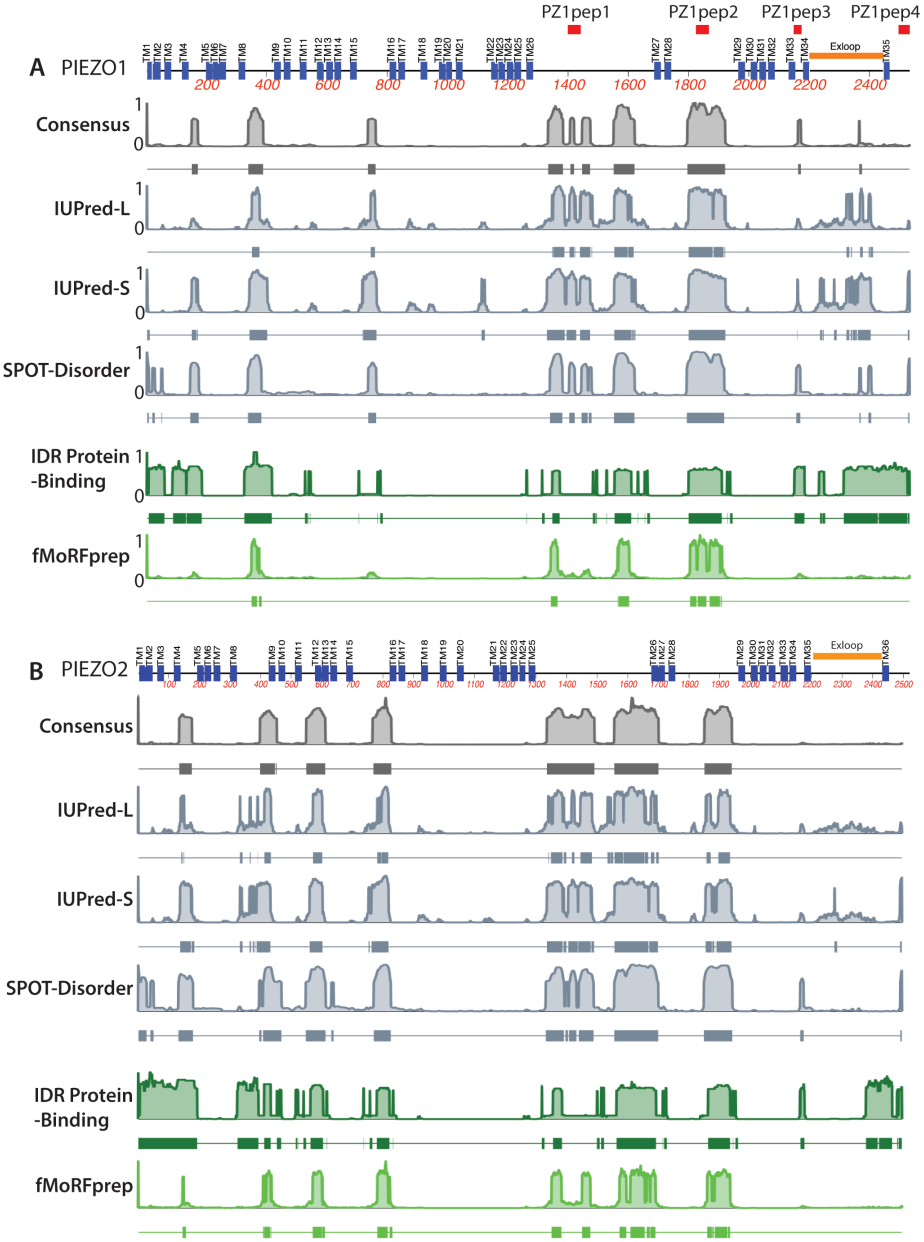


**Figure S1. In silico IDR prediction by DEPICTER**. (**A, B**) IDRs in PIEZO1 (**A**) and PIEZO2 (**B**) proteins are predicted by DEPICTER [1], a prediction algorithm that aggregates results from the multiple servers (IUPred-L and -S: Prediction of Intrinsically Unstructured Proteins. SPOT-Disorder-Single: Accurate Single-Sequence Prediction of Protein Intrinsic Disorder. Disco Protein Binding: Prediction of IDR Protein Binding. fMoRFpred: Fast Molecular Recognition Feature predictor. DisoRDPbind: Predictor of disorder-mediated RNA, DNA, and protein binding regions. Anchor 2: Potential binding sites in disordered regions. DiscoRNA(DNA) Bind: Prediction of Potential RNA (DNA) binding regions. Disordered: Flexible Linker predictor.

DiscoMultipleFunction: Annotations of disordered multifunctional residues), with each algorithm indicated on the left side. Red bars on the top of PIEZO1 denote the sites of PZ1pep1-4.

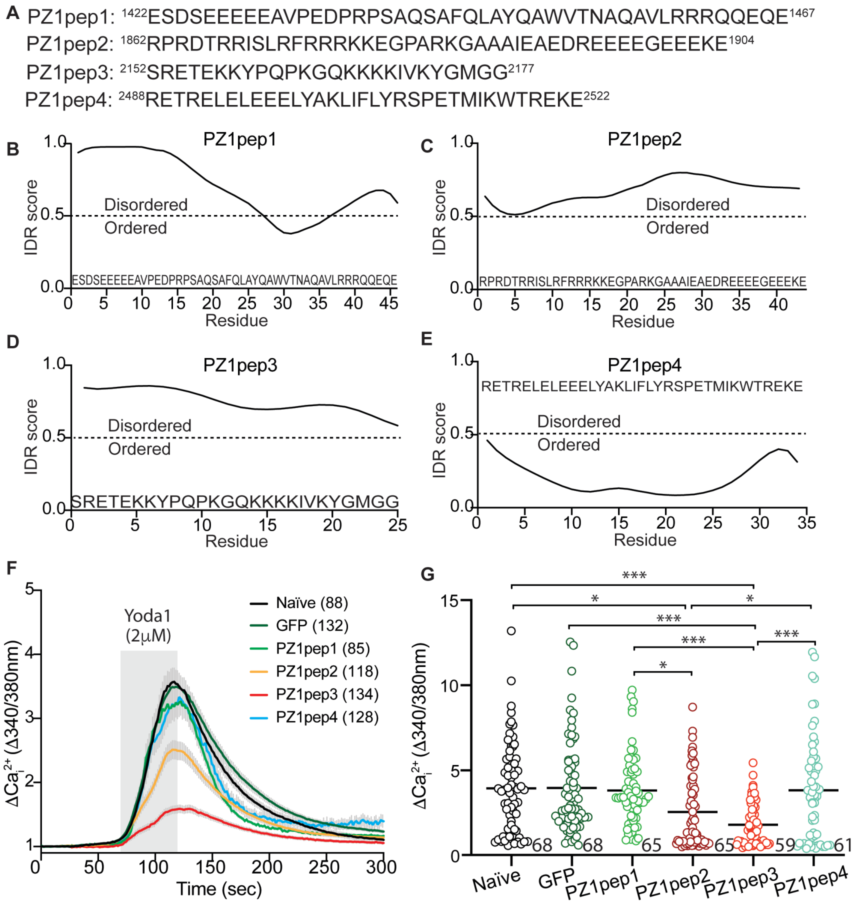



**Figure S2. Disordered features of PZ1pep1-4 and Yoda1-evoked calcium imaging in HELA cells**. (**A**) Amino acid sequences of PZ1pep1-4. (**B-E**) Consensus IDR scores predicted by DEPICTER for PZ1pep1-4. (**F**) Traces of $Ca_i^{2+}$ transient imaging evoked by 30 min infusion of 2μg of Yoda1 after transfection of PZ1pep1-4 into HELA cells, using naïve and GFP-transfected HELA cells as the controls. (**G**) Quantitative comparison of peak increases in $Ca_i^{2+}$ transients across different testing groups; * and *** denote $p<0.01$ and $p<0.001$, respectively; one-way ANOVA and Tukey post hoc.

### Supplementary data

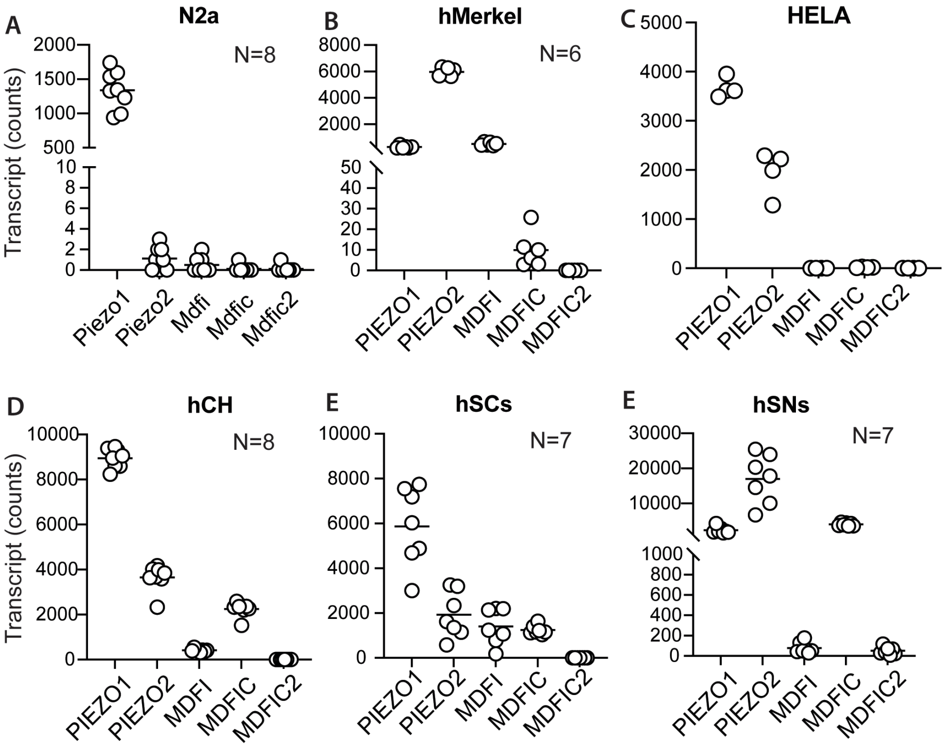



**Figure S3. Interrogation of the scRNAseq data reused from GenBank GEO DataSets.** (**A-D**) The relative transcript abundances of PIEZO1, PIEZO2, MDFI, MDFIC, and MDFIC2 in N2A cells (**A**, GSE301482), hMerkel cells (**B**, GSE214946), HELA cells (**C**, GSE299154), human chondrocytes (hCH) (**D**, GSE168505), human Schwann cells (hSCs) (**E**, GSE303707), and human DRG neurons (hSNs) (**F**).[2]

### Supplementary data

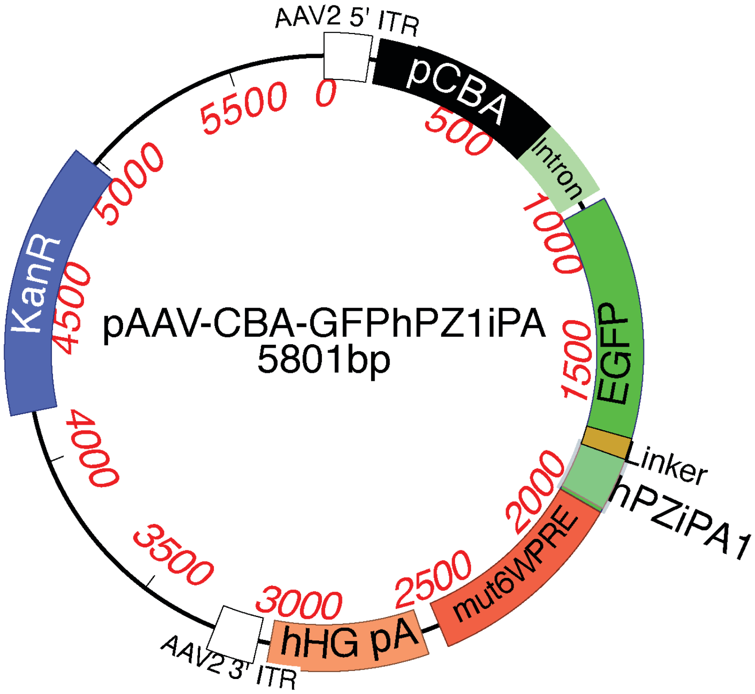


**Figure S4. pAAV-GFPPZ1iPA shuttle plasmid**

### Reference


1 Barik, A., Katuwawala, A., Hanson, J., Paliwal, K., Zhou, Y. & Kurgan, L. DEPICTER: Intrinsic Disorder and Disorder Function Prediction Server. *J Mol Biol* **432**, 3379-3387 (2020).PMID: 31870849

2 Hall, B. E., Macdonald, E., Cassidy, M., Yun, S., Sapio, M. R., Ray, P., Doty, M., Nara, P., Burton, M. D., Shiers, S. *et al.* Transcriptomic analysis of human sensory neurons in painful diabetic neuropathy reveals inflammation and neuronal loss. *Sci Rep* **12**, 4729 (2022).PMC8933403
